# Astrocytes constrain neuronal ensembles encoding sensory modalities

**DOI:** 10.64898/2026.12.07.772021

**Authors:** Andrea Misol-Ortiz, Marta Zaforas, Vanesa Soto-León, Andrés M. Baraibar, Claudia Miguel-Quesada, Elena Fernández-López, Elena Alonso-Calviño, Alfonso Araque, Marta Navarrete, Juan Aguilar, Federico N. Soria, Juliana M. Rosa

## Abstract

The faithful encoding of sensory stimuli depends on the selective recruitment of modality-specific neuronal ensembles, yet the mechanisms that preserve their identity and stability remain poorly understood. Here, we identify astrocytic networks as key regulators of ensemble specificity in the primary somatosensory cortex. Perturbing astrocytic activity selectively destabilizes layer 5 tactile ensembles and alters their cellular composition while sparing supragranular representations. As a result, tactile ensembles incorporate neurons responsive to other sensory modalities, compromising their ability to support accurate tactile perception and enabling them to influence thermal responses. Mechanistically, astrocytes preserve ensemble specificity through a vertically organized network spanning cortical layers and maintains the temporal fidelity of translaminar signal propagation. These findings reveal astrocytic networks as an essential circuit element that constrains neuronal ensemble recruitment and membership, preserves sensory specificity, and maintains the fidelity of cortical representations underlying sensory perception.

## INTRODUCTION

Sensory perception relies on the ability of cortical circuits to generate neural representations that preserve the identity of external stimuli despite continuous transformations across successive stages of processing. A fundamental challenge for the brain is therefore to ensure that the appropriate neurons are recruited into a sensory representation while minimizing interference from competing signals. In the primary somatosensory cortex (S1), this process emerges from patterns of activity that are selectively amplified, integrated and propagated across interconnected neuronal populations generating a categorical structure of the input features. Failures of this process contribute to sensory dysfunction across diverse conditions such as autism spectrum disorder (ASD)^1,2^ or neuropathic pain^3^. Similarly, the development of neuroprosthetic devices capable of restoring naturalistic somatic sensation depends critically on reproducing the cortical activity patterns normally engaged by natural touch^4^. Despite their importance, the circuit mechanisms that preserve sensory ensemble specificity remain poorly understood.

A prevailing framework proposes that sensory information is represented by neuronal ensembles, coordinated populations of neurons whose collective activity encodes specific stimuli and percepts^5^. Ensemble recruitment is shaped by receptive field properties that constrain neuronal responsiveness, or synaptic connectivity and recurrent networks that set the threshold for coordinated co-activation^6,7^. Additionally, plasticity mechanisms including Hebbian strengthening and inhibitory tuning refine ensemble participation based on experience^8^, and top-down inputs and neuromodulatory signals further bias synchronization according to context to increase precision^9^. Yet sensory representations are not formed within a single cortical layer. In S1, thalamocortical inputs are transformed through sequential interlaminar processing before converging onto layer 5 (L5) pyramidal neurons, the principal cortical output population linking sensory processing to perception and behaviour^10^. Therefore, sensory specificity requires coordinated propagation of activity across the cortical column to recruit appropriate L5 ensembles while limiting recruitment from populations responsive to other modalities^11,12^. How this translaminar processing preserves ensemble selectivity remains unknown.

Astrocytes are uniquely positioned to contribute to this process. Through regulation of synaptic transmission, extracellular ions, neurotransmitter clearance, and calcium-dependent signalling, astrocytes exert control over neuronal excitability and network dynamics^13–16^. Moreover, astrocytes form extensive gap junction-coupled networks that span cortical territories and multiple layers, providing an anatomical substrate for coordinating activity beyond individual neuronal microcircuits^17–19^.

Here we test the hypothesis that astrocytic networks constitute a cortical mechanism for preserving sensory specificity during translaminar processing. Combining cellular-resolution recordings, astrocyte-specific manipulations, and sensory-guided behavioural paradigms, we show that astrocytic networks regulate the propagation of sensory activity within S1 column and are required for the selective recruitment of L5 neuronal ensembles encoding tactile stimuli. Disruption of astrocytic coupling degrades modality-specific representations and impairs sensory discrimination. These findings identify astrocytic networks as a functional component of the cortical circuitry that transforms sensory inputs into coherent, identity-preserving representations.

## RESULTS

### Astrocytic network disruption impairs feature-specific encoding in L5 neuronal ensembles

To determine the contribution of astrocytes to sensory encoding in S1, we used microendoscopic Ca^2+^ imaging to monitor neuronal activity while chemogenetically perturbing astrocyte GPCR signaling as mice freely explored a two-compartment arena containing distinct surface textures (coarse vs fine, **Fig. 1**). For that, we injected a combination of AAV9-CAMKII-GCaMP6f and AAV5-GFAP-hM3D(Gq)-mCherry vectors into the S1 hindlimb/forelimb (HL/FL) region to drive expression of the Ca^2+^ indicator GCaMP6f in excitatory neurons and Gq-coupled DREADDs selectively in astrocytes, respectively (**Fig. 1a, Extended Data Fig. 1a,b**). A gradient-index (GRIN) prism lens was subsequently implanted to enable simultaneous cellular-resolution imaging across cortical layers (**Fig. 1b-c, Extended Data Fig. 1c**). Averaged depth-projected images allowed the identification of L2/3, L4 and L5, from which fluorescence traces from individual ROIs were extracted (2145 total ROIs, 429 ± 191 active ROIs per mouse, **Extended Data Fig. 1d**).

**Figure 1:**
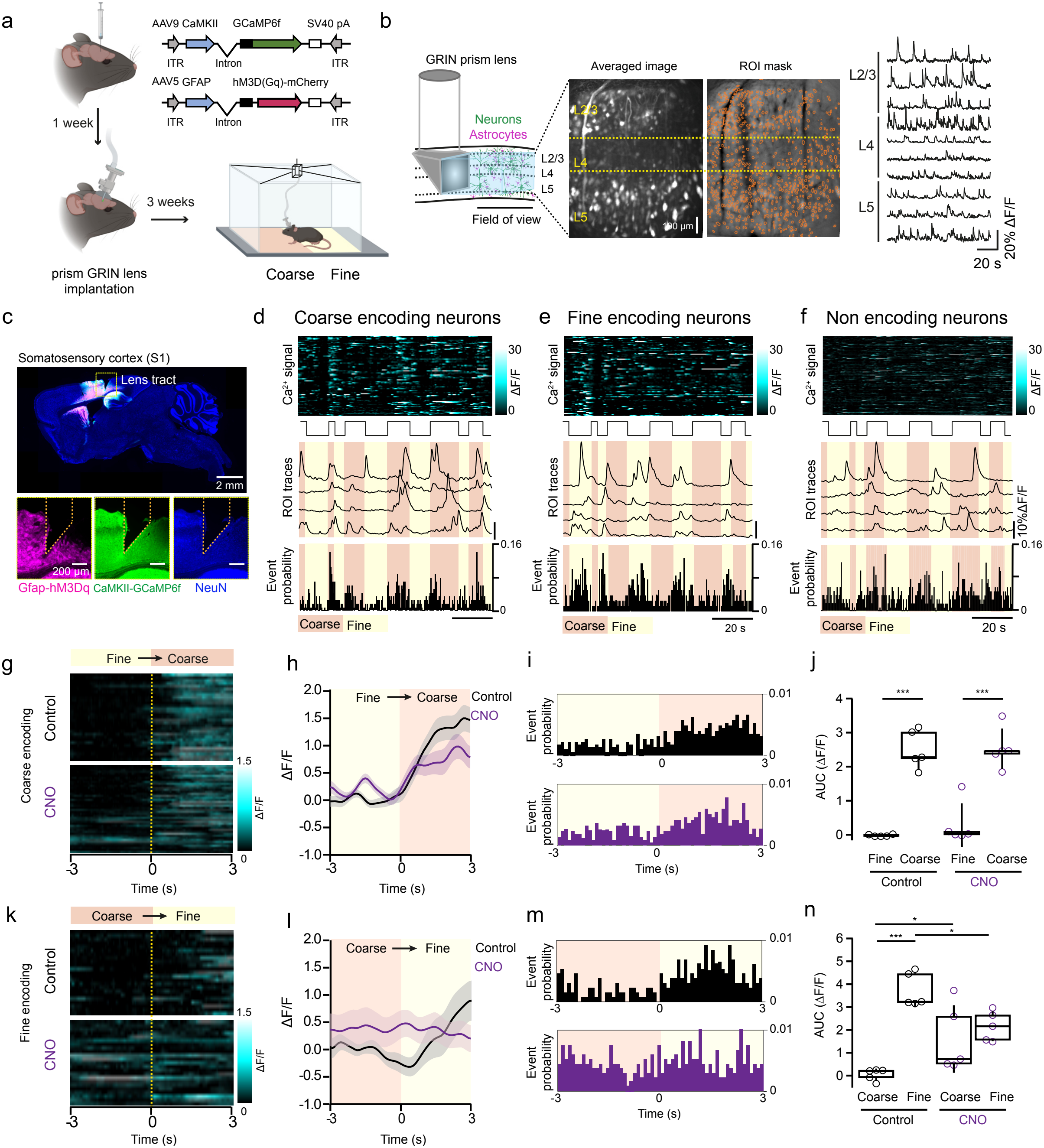
Astrocyte perturbation selectively disrupts feature-specific L5 encoding. a, Experimental timeline. **b,** Representation of the imaging field and ROI mask obtained through the GRIN prism lens spanning cortical layers L2/3, L4, and L5. Right: original traces showing spontaneous neuronal activity obtained with miniscope. **c,** Post hoc histological validation of neuronal GCaMP6f expression, astrocytic hM3D(Gq)-mCherry expression, and prism lens placement. Representative datasets of coarse-encoding **(d)**, fine-encoding **(e)** and non-encoding **(f)** neurons from L5 neurons. Panels show (top) population heat maps of calcium responses, (middle) representative ROI traces, and (bottom) event probability over time aligned to texture transition. **g,** Exampled heatmap of neuronal calcium activity from the coarse encoding population during fine to coarse transition. **h,** Coarse-encoding population activity during texture transitions (± 3 second window) between fine and coarse tactile inputs under control conditions (black) and following CNO (magenta). **i,** Event probability across the same transition period. **j,** Quantification of the AUC of calcium responses during transition epochs for coarse-encoding population. **k,** Exampled heatmap of neuronal activity from the fine encoding population during coarse to fine transition. **l,** Fine-encoding population activity during texture transitions (± 3 second window) under control conditions (black) and following CNO (magenta). **m,** Event probability across the same transition period. **n,** Quantification of the AUC of calcium responses during transition epochs for the fine-encoding population. Mixed-effects model; ***p < 0.001; *p < 0.05; n = 1155 L5 ROIs from 5 mice.

Hierarchical clustering was then used to classify ROIs based on their Ca^2+^ profiles, independently of texture information, and then each cluster was aligned to texture transitions to determine their correlates. Within the output L5, 54.2 ± 2% of the recorded neurons could be classified in two groups: coarse-encoding (33.7 ± 2%, **Fig. 1d**) and fine-encoding (20.4 ± 1.9%, **Fig. 1e**). The remaining 45.7 ± 1.9% neurons exhibited heterogeneous dynamics around texture transition and were categorized as non-encoding (**Fig. 1f**). Population distribution was similar across layers and animals (2-way ANOVA_layerxcoding_ F_(4,36)_ = 1.28, p = 0.294) (**Extended Data Fig. 2a**). To determine the astrocyte contribution to these encoding patterns, the next day mice received the selective DREADD ligand clozapine-N-oxide (CNO, 3 mg/kg i.p.) to chemogenetically activate astrocytes one hour before returning to the arena. CNO activation of astrocyte Gq-coupled receptors drives a sustained elevation of intracellular Ca^2+^ that disrupts the physiological astrocytic feedback during neuronal activation that is maximum 45 minutes after injection and lasts about 3 hours, as previously shown^15^. Within L5, coarse-encoding neurons maintained their texture preference after CNO (**Fig. 1g,h**); however, fine-encoding neurons lost their selectivity, exhibiting sustained Ca²⁺ activity during exploration of both textures (**Fig. 1k,l; Extended Data Fig. 2b**). This selective impairment was further supported by quantitative measurements of overall responsiveness to texture transition (*i.e.* event probability and area under the curve (AUC)), which were preserved in coarse-encoding neurons (**Fig. 1i,j**) but significantly reduced in fine-encoding neurons (**Fig. 1m,n**). On the contrary, neurons in L2/3 largely preserved their selectivity for both coarse and fine textures following astrocytic perturbation (**Extended Data Fig. 3a-k**). Together, these results indicate that astrocytes are required for the discriminative properties of L5 neurons encoding textures.

To determine whether the disruption of L5 encoding translated into behaviour, the mice’s ability to detect and respond to grating cues was evaluated using a square arena divided into four quadrants, each featuring a distinct texture (**Extended Data Fig. 4a,b**). Gq-DREADD were bilaterally expressed in both forelimb (FL) and HL S1 astrocytes (n = 10 mice). In control conditions, mice explored all quadrants equally, showing no innate preference for texture. In contrast, CNO significantly reduced the time spent on the finest texture while increasing occupancy of the coarsest-texture quadrant (**Extended Data Fig. 4c)**. The number of texture transitions, entries in each texture, rest time and total movement time were unchanged between both conditions showing no off-target effects of CNO on locomotion (**Extended Data Fig. 4d-g**). Given the absence of baseline preference, this behavioural shift is consistent with a diminished ability to discriminate subtle tactile features, in agreement with the loss of fine-texture selectivity observed in L5 population encoding. Therefore, astrocytic perturbation alters tactile acuity, rather than producing a generalized reduction in sensory responsiveness.

To better define the contribution of astrocytes to the recruitment of the neuronal units encoding touch, we mapped the spatial organization of tactile-responsive L5 ensembles to the application of Von Frey filaments (4 g) to the hindpaw plantar surface. This protocol ensured that neuronal recruitment reflected controlled mechanical stimulation rather than differences in exploratory dynamics or surface geometry of the graded surface (**Fig. 2a**). Tactile representations were identified using an unsupervised model-free algorithm previously developed to detect stimulus-locked neuronal ensembles^8^ that take in consideration both the temporal recruitment and the response fidelity (**Fig. 2b,c**). Neuronal ensembles About 37.4 ± 6% of L5 neurons participated in tactile encoding, comprising ON-responsive ensembles (25.8 ± 4.5%) and OFF-responsive ensembles (11.6 ± 1.7%), whereas 62.6 ± 6% of neurons were classified as non-participating units (NON) (**Fig. 2d**). Following astrocyte perturbation with CNO, categories’ distribution was significantly altered (Bowker’s test *x*^2^(2) = 28.25, p < 0.0001). The proportion of ON ensembles decreased to 17.5 ± 2.8% (p = 0.04), accompanied by an increase in NON neurons (71.8 ± 5.3%, p = 0.028), whereas OFF ensembles remained relatively stable (10.7 ± 3.1%, p = 0.362). ROI transition analysis per animal revealed that the redistribution of response categories was driven predominantly by the silencing of previously tactile responsive neurons (**Fig. 2e**), with ON→NON (15.8 ± 2.4%) and OFF→NON (7.8 ± 1.6%) transitions occurring more frequently than transitions in the opposite direction (McNemar’s tests: χ²(1) = 21.45, p = 3.64 × 10⁻⁶ and χ²(1) = 8.22, p = 0.0041, respectively) (**Fig. 2f,g**). Nevertheless, CNO also recruited a subset of previously non-responsive neurons into ON and OFF categories (NON→ON: 9.2 ± 1.3%; NON→OFF: 5.3 ± 1.1%), with recruitment into the ON state significantly more frequently than recruitment into the OFF state (106 vs 57 ROIs; *x*^2^(1) = 29.46, p = 5.7 × 10⁻⁸). Category’s distribution and ROI transition per animal within L2/3 population showed no significant effects following astrocyte perturbation (Bowker’s test, χ²(3) = 3.89, p = 0.274; **Extended Data Fig. 5**), consistent with a relative preservation of tactile ensemble membership in L2/3 and in line with the findings from Extended Data Fig. 3.

**Figure 2:**
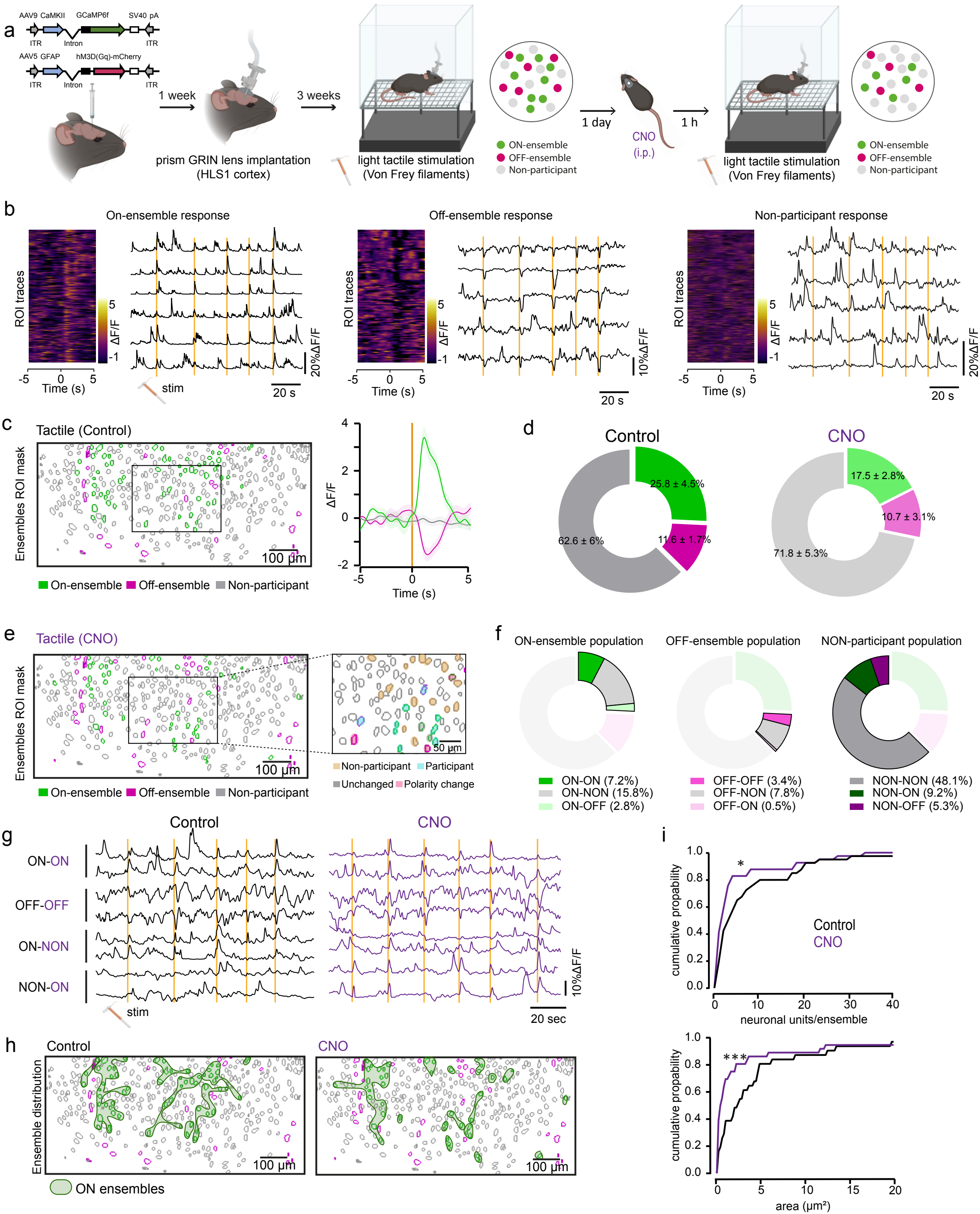
Astrocyte perturbation affects the composition and stability of tactile-evoked neuronal ensembles. a, Experimental design. **b,** Representative heatmaps and Ca^2+^ traces aligned to tactile stimulation showing evoked neuronal responses in control for ON-ensemble, OFF-ensemble, and non-participating neuronal populations. **c,** Example of a L5 field-of-view obtained with miniscope showing the spatial map distribution of ON (green), OFF (magenta) and NON-ensemble (gray). Right: averaged Ca^2+^ signal in response to touch within each ensemble. **d,** Percentage of units participating in each ensemble in control or CNO condition. **e,** Examples of ensemble transitions between conditions, illustrating units that after CNO became activated, silenced, unchanged or exhibited change in polarity. **f,** Percentage of ensemble transition between conditions. **g,** Ca^2+^ traces showing examples of neurons that preserved the response specificity after CNO or exhibited changes in responsiveness. **h,** Example of the area occupied by ON ensemble membership before (control) and after CNO. Each connected green area represents a different ensemble. **i,** Cumulative distribution of neuronal units within ensembles (top) or area occupied by the ensembles (bottom) before and after CNO. Kolmogorov-Smirnov test *p < 0.05, ***p < 0.001. n = 1155 ROIs from 5 mice.

Astrocyte perturbation also altered the structural properties of ensembles. ON-responsive ensembles exhibited spatially organized distribution with constrained functional microcircuits rather than randomly distributed (**Fig. 2h**). Following CNO, these same ensembles showed a significant reduction in the number of neuronal units with consequent reduction in the spatial area (**Fig. 2i**). Additionally, the new recruited units were normally grouped into small microcircuits, indicating that astrocytes are required to maintain the selective recruitment and spatial organization of tactile-responsive L5 ensembles. Therefore, rather than uniformly reducing neuronal responsiveness, astrocyte perturbation selectively destabilizes ensemble composition, providing a circuit mechanism that may underlie the impaired tactile discrimination observed in behaving animals.

### Astrocyte-dependent ensemble recruitment is required for normal tactile responsiveness

We then asked whether the altered composition of tactile ensembles after disrupting astrocyte activity could retain their behavioural relevance (**Fig. 3**). To addressed that, we used the Fos2A-iCreER mice (fosTRAP-Cre) to selectively express Channelrhodopsin-2 (ChR2) in S1 neurons activated by von Frey stimulation either under control conditions or during astrocyte chemogenetic activation (**Fig. 3a,b**). An optic fiber was placed at 500 µm to stimulate trapped neurons in infragranular layers. Validation experiments using bilateral viral injection of a Cre-dependent tdTomato reporter, showed neuronal trapping (*i.e*. tdTomato-labeling) following paw stimulation mostly in the contralateral hemisphere thereby confirming the specificity of the technique (**Extended Data Fig. 6)**. During light-on and light-off trials, we measured paw withdrawal probability across von Frey filaments. The psychometric curve in **Fig. 3c** showed that opto-reactivation of neurons tagged under control conditions enhanced tactile withdrawal responsiveness. In contrast, opto-reactivation of ensembles trapped during astrocyte perturbation failed to increase responsiveness compared to light-off (**Fig. 3d**). These findings demonstrate that while ensembles formed under physiological conditions are capable of amplifying tactile detection when reactivated, ensembles recruited during astrocyte perturbation no longer encode tactile information with sufficient specificity to support tactile perception.

**Figure 3:**
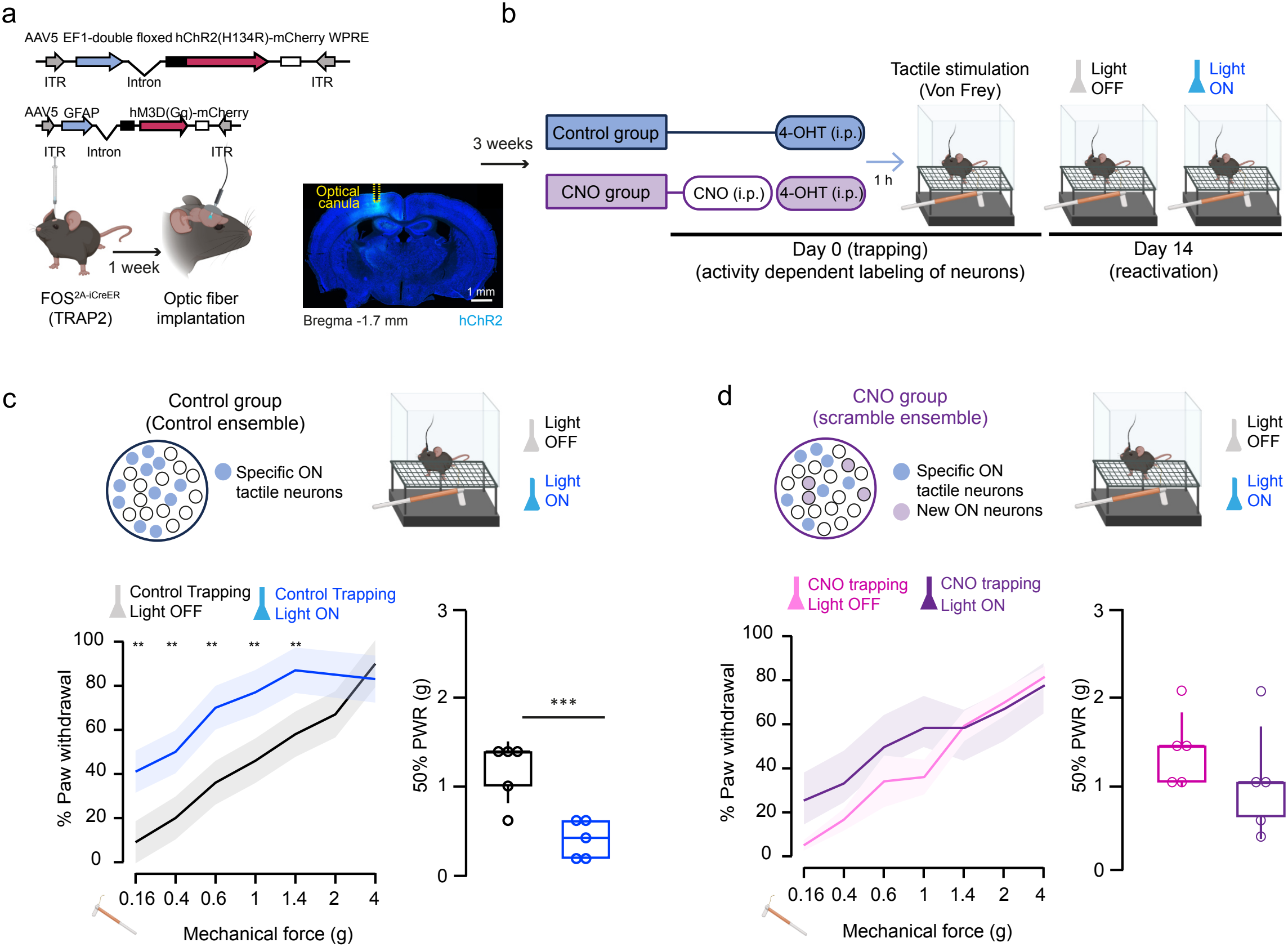
Optogenetic reactivation reveals a loss of tactile ensemble efficacy after astrocyte perturbation. a, Experimental strategy for activity-dependent trapping of tactile-responsive neurons in TRAP2 mice and their subsequent optogenetic reactivation. Representative histological reconstructions showing fiber placement and labeled neuronal populations in S1. **b,** Activity-dependent neuronal labeling was performed in TRAP2 mice during tactile stimulation using von Frey filaments. ChR2-expressing neurons were permanently tagged by 4-OHT administration and reactivated 14 days later by optogenetic stimulation. A separate group received chemogenetic activation of astrocytes (GFAP-hM3D(Gq)) with CNO during the trapping period (CNO group, astrocyte-perturbed ensemble). **c,** Left: Tactile responsiveness assessed by increasing von Frey filaments during reactivation of neurons trapped in control conditions. Responses during light OFF (black) or light-ON (blue, optogenetic stimulation). Right: Bar graph showing the von Frey filament given 50% paw withdrawal response (PWR). **d,** Left: Tactile responsiveness assessed by von Frey filaments during reactivation of neurons trapped during CNO activation. Responses during light OFF (magenta) or light-ON (purple, optogenetic stimulation). t-test p < 0.001. n = 5 mice.

### Astrocyte perturbation alters the sensory specificity of tactile neuronal ensembles

S1 receives inputs from different modalities including touch, temperature, nociception and proprioception that converge within overlapping local circuits (**Fig. 4a**). We therefore asked whether L5 neuronal units that gained tactile responsiveness after astrocyte perturbation acquired mixed sensory representations, which could explain the lack of tactile acuity in the CNO-trapped optotagging experiment. To address this, we used the same GRIN-lens-implanted animals in which tactile neurons were mapped and applied thermal stimulation (38 ℃) to the hindlimb plantar surface using an infrared beam (**Fig. 4b**). Thermal stimulation also showed ON (32.9 ± 4.5%), OFF (17.8 ± 2.4%) and non-participant neurons (49.3 ± 6.1%), with ensembles grouped in spatially defined clusters that intermingled with tactile units (**Fig. 4c**). Comparison between tactile and thermal ensembles showed that most OFF/ON neurons were unimodal for their respective modality (14.87 ± 0.7% and 28.18 ± 2.2%, respectively), while approximately 22.5 ± 6.3% of ROIs were responsive for both touch and temperature, that is, polymodal (**Fig. 4d,e**). Among neurons that gained tactile responsiveness after CNO, 51.6 ± 8.9% were previously unimodal for temperature (ON units: 31 ± 6.7% and OFF units: 20.6 ± 5.3%, p = 0.27) (**Fig. 4f**), showing that neurons from another modality (i.e. temperature) became activated by touch after astrocytes perturbation. Moreover, neurons that lost tactile responsiveness after CNO included both touch-unimodal and polymodal neurons, with no significant differences between groups (p = 0.716) or ON vs OFF (unimodal ON vs OFF p = 0.146; polymodal ON vs OFF p = 0.179) (**Fig. 4g)**. Together, these findings indicate that astrocyte perturbation not only reshapes tactile ensemble membership through the loss and recruitment of neurons but also alters the sensory composition of the recruited population, promoting cross-modal recruitment and reducing modality specificity.

**Figure 4.**
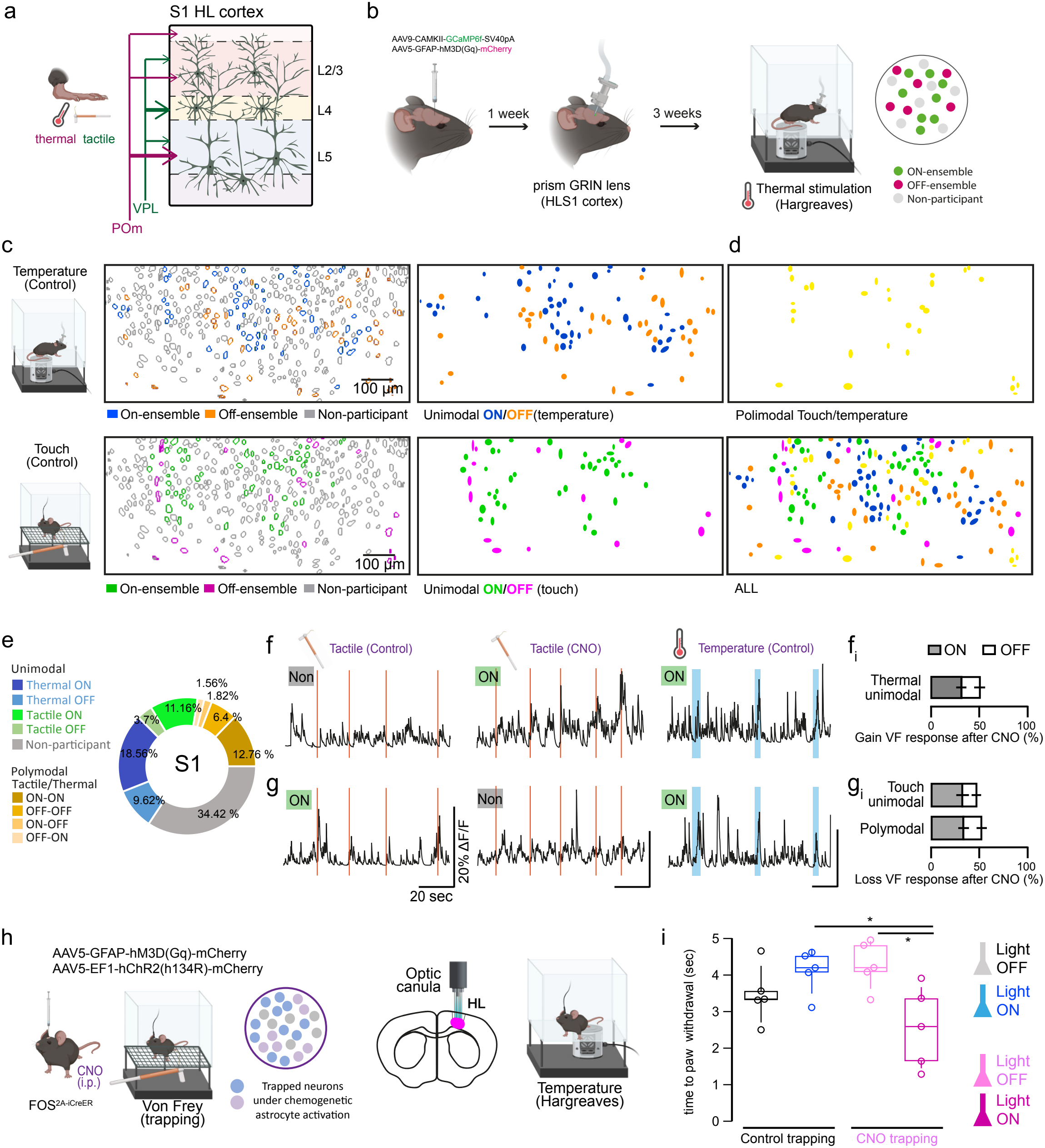
Cross-modal recruitment into L5 tactile ensemble and effects on thermal withdrawal. a, Schematic showing the layering structure of S1 and the afferent inputs across layers. Arrows represent the origin of the thalamic inputs from POm (posterior medial nucleus, magenta) and VPL (ventral posterolateral nucleus, green) and thickness represents the strength of the inputs. **b,** Left: Viral strategy and miniscope placement. Middle: Thermal stimulation was applied in control conditions. Right: Schematic of ensembles. **c,** L5 FOV showing neuronal ROIs classified as ON-ensemble, OFF-ensemble, or non-participant in response to thermal (top) or tactile (bottom) stimulation in the same animal. Only unimodal ROIs are shown. Representation is from the same animal in Figure 2. **d,** The same FOV showing polymodal ROIs for touch and temperature (top) and all classifications together (bottom). **e,** Proportions of neurons classified into the different functional categories. **f-g,** Representative Ca^2+^ traces showing changes in response to modalities across conditions. Note the unimodal temperature ROI that became responsive to touch after CNO **(f)** and a polymodal ROI that lost tactile responsiveness after CNO. **f_i_,** Proportions of thermal ROIs that were incorporated into touch ensembles after CNO. **g_i_,** Proportion of unimodal to touch and polymodal ROIS that lost tactile responsiveness after CNO. **h,** Strategy for activity-dependent trapping of tactile-responsive neurons using Fos2A-iCreER under CNO and optogenetic tagging during thermal stimulation. **i,** Normalized withdrawal latency during thermal stimulation (Hargreaves test) with optogenetics reactivation of neurons tagged under control conditions or during chemogenetic astrocyte perturbation. n = 1155 ROIs from 5 mice. Behaviour: n = 5 fosTRAP2 mice.

We next asked whether reactivating neurons tagged during touch could influence thermal responsiveness. In the same TRAP2 mice used for tactile testing, we measured paw withdrawal latency during thermal stimulation with and without optical reactivation. (**Fig. 4h**). Consistent with the modality specificity of tactile ensemble, reactivating neurons tagged under control conditions produced no significant change in thermal withdrawal latency, although a trend to increase was found possible due to the trapping of polymodal neurons (**Fig. 4i**). In contrast, reactivating neurons tagged during astrocyte perturbation decreased thermal withdrawal latency. Together, these findings indicate that astrocyte perturbation disrupts the modality specificity of tactile ensembles, promoting the incorporation of thermally responsive neurons and enabling the resulting ensembles to influence behavioural responses to a previously unrelated sensory modality.

### Astrocytes contribute to the timing of cortical translaminar responses

Our data demonstrates that astrocyte manipulation disrupted sensory encoding in L5, while largely preserving the representation of sensory information in L2/3. This layer-specific dissociation raises the possibility that the observed change in L5 arises, at least in part, from alterations in the transfer of information between supragranular and infragranular circuits, affecting how sensory features are ultimately represented by L5 neuronal ensembles^20^. To test this possibility, we used multichannel *in vivo* electrophysiology to characterize the temporal sequence of sensory-evoked potentials (SEPs) across the canonical L4→L2/3→L5 cortical pathway in mice expressing Gq-DREADDs in astrocytes (**Fig. 5a**). Contralateral hindlimb stimulation (2 mA, 0.2 ms, 0.5 Hz) elicited sequential SEP across S1 HLCx, with CNO significantly delaying the onset of L5 responses (**Fig. 5b**). Because local field potentials (LFPs) provide limited spatial resolution^21^, we transformed SEPs into current source density (CSD) profiles to resolve the spatiotemporal dynamics of translaminar synaptic activity and to obtain anatomically constrained estimates of effective connectivity among layers (**Fig. 5c,d**)^22,23^. Layer-specific CSD traces were then derived by spatially averaging channels within each layer, yielding characteristic sink–source patterns that provide a temporal readout of the evoked activity through the cortical column^24–26^. Following CNO, the early CSD sink in L4, corresponding to the initial cortical response to incoming input, was unchanged (**Extended Data Fig. 7a-c**). In contrast, L5 onset was significantly delayed in CNO, whereas L2/3 currents showed a trend toward reduced amplitude (p = 0.064) (**Extended Data Fig. 7d-f**), suggesting that astrocyte perturbation does not substantially alter the initial cortical recruitment, but instead modifies the strength and temporal progression of activity across layers.

**Figure 5.**
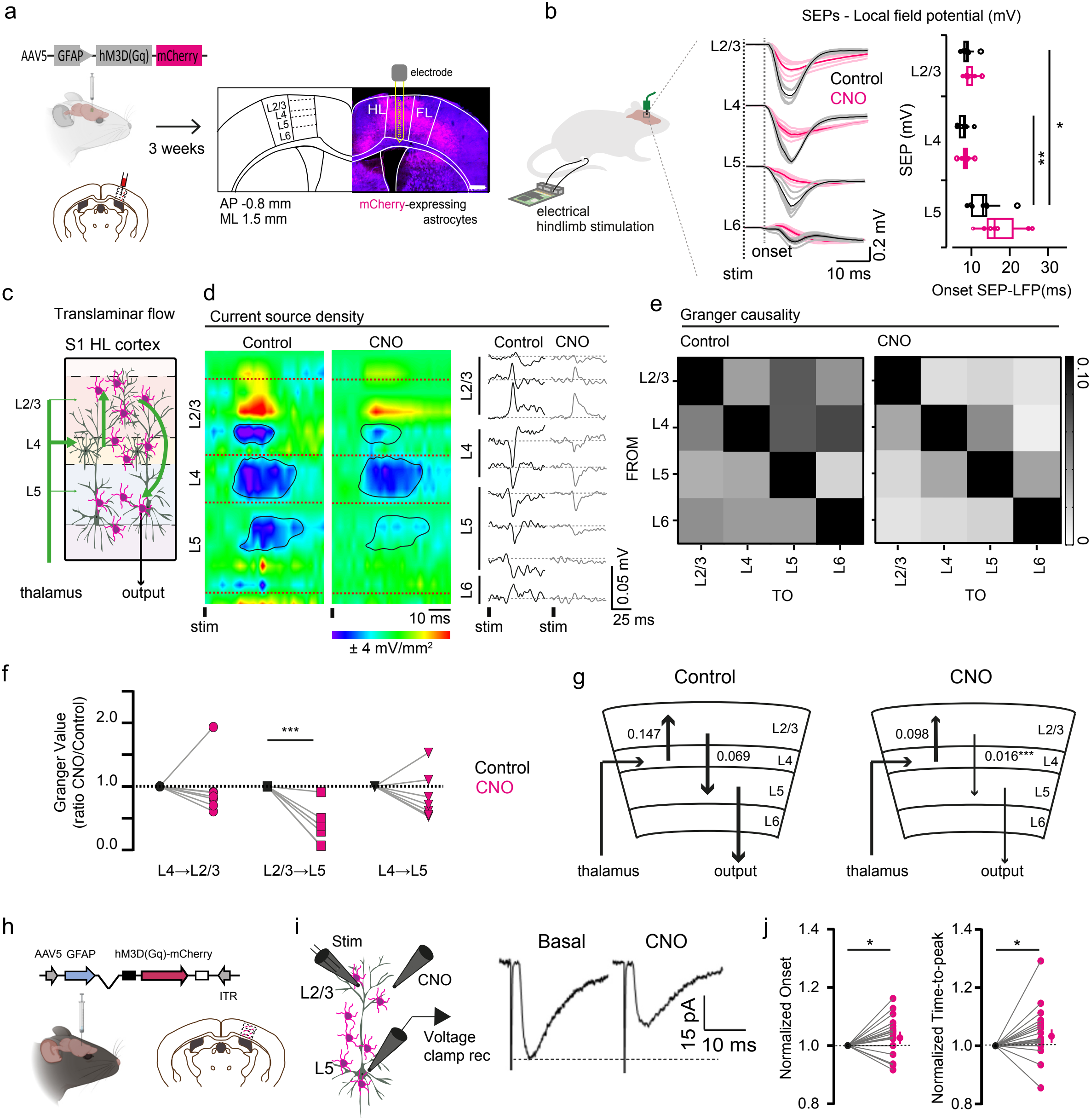
Astrocytes contribute to translaminar cortical information flow in S1. a, Experimental strategy showing AAV5-GFAP-hM3D(Gq)-mCherry expression in HLCx astrocytes and the placement of laminar recording electrodes across cortical layers. **b,** Schematic of electrical stimulation. Left: sensory-evoked potentials (SEPs) recorded across cortical layers following hindlimb stimulation in control (black) or following CNO (magenta). Light grey or pink traces represent the different channels within the layer and the solid traces the averaged trace. Right: quantification of the SEP onset within each layer and condition. **c,** Schematic of S1 layers showing the canonical information flow (arrows). **d,** Left: heat map showing CSD sinks and sources in response to hindpaw stimulation. Right: Representative CSD traces from channels across cortical layers in control (black) and CNO (gray) condition. **e,** Granger causality matrices showing functional interactions between cortical layers under control conditions and following CNO. **f,** Quantification of Granger causality changes between layers after astrocyte activation, expressed as the ratio of CNO to basal (control) values. **g,** Schematic summary of the effects of astrocyte perturbation on translaminar information flow and cortical output pathways. Arrows represent the strength of the layer connectivity. **h,** Experimental configuration for whole-cell voltage-clamp recordings in L5 neurons combined with L2/3 electrical stimulation and astrocyte-specific hM3Dq activation. Brain slices were obtained from mice expressing Gq-DREADD in astrocytes. **i,** Example of EPSCs recorded under basal and CNO conditions. **j,** Quantification of response onset latency and time-to-peak normalized to basal values. Data are presented as mean ± SEM. 2-way ANOVA and student t-test *p < 0.05, **p < 0.01, ***p < 0.001. n = 7 mice.

To directly assess the temporal relationship between layers, we applied time-domain Granger causality (GC) analysis to the evoked CSD traces (**Fig. 5e**). GC estimates showed strong predictive power of L2/3 driving L5 activity in response to paw stimulation, confirming intralaminar connectivity as previously described^24,25^. Notably, information flows from L2/3 to L5 showed decreased GC values following CNO (p < 0.05), indicating weakened temporal coupling of intracortical signal propagation (**Fig. 5f,g)**. To confirm this finding, we analysed whole-cell patch-clamp recordings from L5 pyramidal neurons while electrically stimulating L2/3 in brain slices from Gfap-hM3D(Gq) DREADD injected mice to directly assess the synaptic transfer from supragranular input onto L5 pyramidal neurons (**Fig. 5h,i**, data not previously analysed from^27^). Astrocyte chemogenetic perturbation altered the kinetics of L2/3-evoked EPSCs in L5 neurons (n = 25 paired neurons) by increasing onset latency (p = 0.038) time-to-peak (p = 0.04), consistent with the delayed recruitment of L5 activity observed in the CSD recordings (**Fig. 5j**).

These findings link astrocytes to preservation of the temporal fidelity and efficacy of supragranular to infragranular information transfer, thereby creating the conditions necessary for the selective recruitment of modality-specific L5 neuronal ensembles.

### Adrenergic stimulation evokes vertical astrocytic calcium spread

Having established that astrocyte perturbation disrupts interlaminar information flow, we hypothesized that cortical astrocytes might exhibit a connected network to facilitate the translaminar propagation. To address that, we used *ex vivo* imaging of GCaMP6f indicator in astrocytes to define the intrinsic organization of the astrocytic network in response to focal application of agonists known to drive S1 activation during sensory processing: glutamate (Glut), GABA, and norepinephrine (NE) (**Fig. 6, Extended Data Fig. 8**). GCaMP6f was expressed in astrocytes by using the *cyto* sequence of the AAV5-gfaABC1D-GCaMP6f vector allowing it to monitor large-scale cytosolic Ca^2+^ propagation (**Fig. 6a**). Bath application of tetrodotoxin (TTX, 2 µM) was used to isolate astrocyte-response from neuronal activity (**Fig. 6b,c)**. All three agonists, but not ACSF control solution, reliably elicited Ca²⁺ transients in local astrocytes that were abolished by antagonism of ionotropic/metabotropic/NMDA Glut (MPEP, CNQX, D-AP5) or GABA_A/B_ (bicuculline, saclofen) receptors, respectively (**Fig. 6c**). For both Glut and GABA, stimulation of astrocytes across layers generated a Ca^2+^ signal restricted to a few micrometers (**Extended Data Fig. 8**). The lack of Ca^2+^ propagation indicates that astrocyte activation to synaptically relevant neurotransmitters (Glut and GABA) remains spatially confined within the activated circuit.

**Figure 6:**
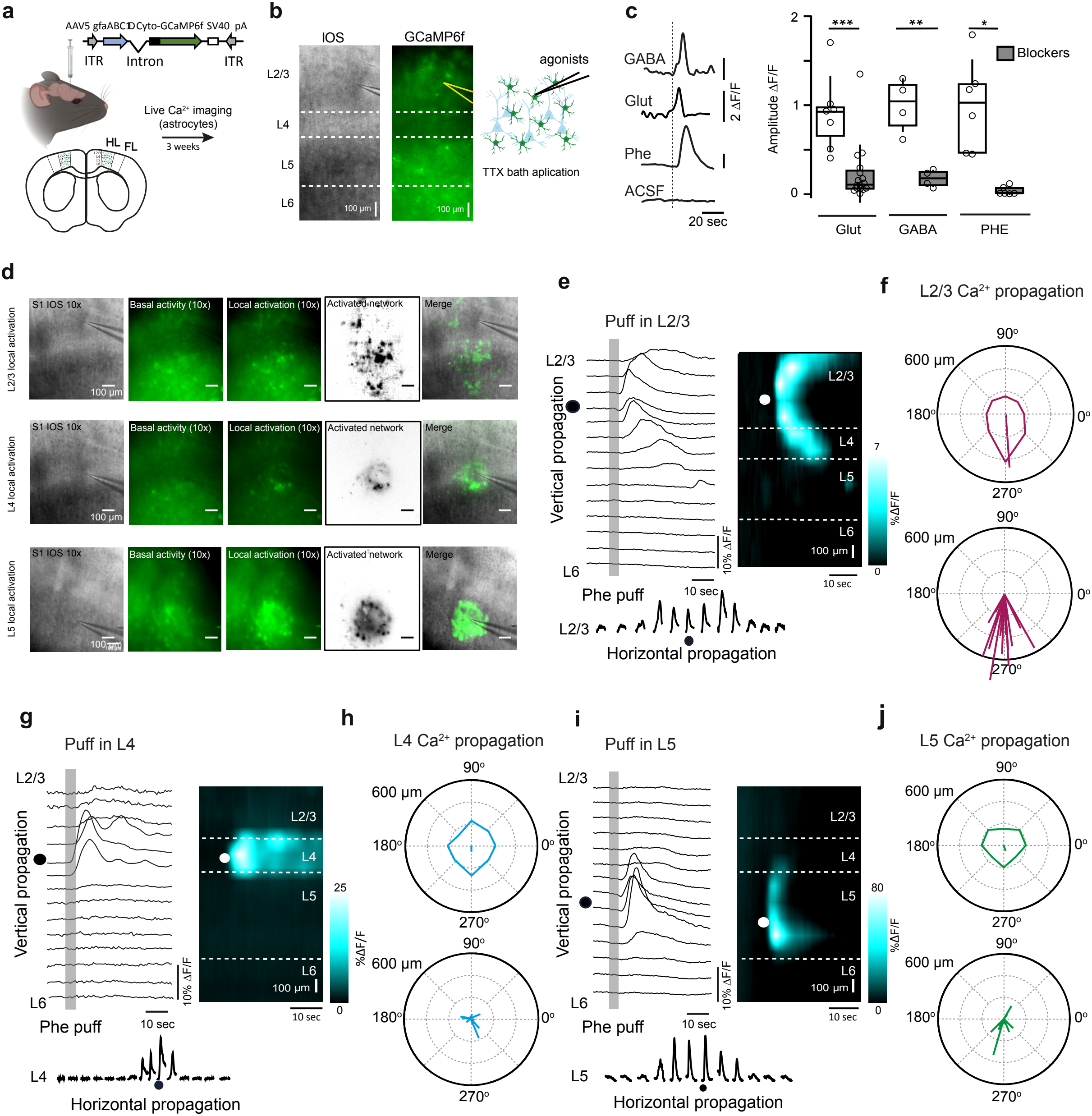
Layer-dependent astrocytic Ca²⁺ network propagation in S1. a, Experimental strategy for astrocyte-specific expression of GCaMP6f and ex vivo imaging from S1 brain slices. **b,** Intrinsic optic signal (IOS) from S1 brain slice depicting layers and the epifluorescence image of GCaMP6f signal in astrocytes with a 10x objective. Glass pipette used for agonist application. TTX (2 µM) was applied throughout the experiment. **c,** Left: Ca²⁺ traces illustrating astrocytic responses following agonist application. Right: Averaged Ca^2+^ response in L5 astrocytes evoked by Phe, glutamate, and GABA under control conditions, and in the presence of specific pharmacological blockers. (Glut: 7 cells from 4 mice, Glut blockers: 16 cells from 4 mice, GABA: 4 cells from 3 mice, GABA blockers: 4 cells from 3 mice, PHE: 6 cells from 4 mice, Prazosin: 6 cells from 4 mice). Dots represent individual cells. **d,** Images representing the spread of the astrocytic network activity following Phe application of astrocytes in each cortical layer. Left: IOS signal; Middle: epifluorescence signal before (basal activity) and right after Phe application (local activity). Right: Maximum activated astrocytic network in response to local Phe application. **e,** Spread of Ca^2+^ network in response to Phe puff in L2/3 astrocytes across vertical and horizontal ROIs within the FOV. Heatmap showing the spread of network activity following Phe puff. Black and white dots represent the position of the pipette. **f,** Top: Polar plots depict the averaged spatial spread of astrocytic Ca²⁺ signal from the stimulation site. Line represents the averaged vector strength and directionality. Bottom: Normalized vector sum of all L2/3 stimulation showing the directionality of the Ca^2+^ spread across the astrocytic network. (n = 15 cells from 5 mice). **g-h,** The same representation for stimulation of L4 (n = 10 cells from 5 mice) or **(i,j)** L5 astrocytes (n = 9 cells from 4 mice). Data are presented as mean ± SEM. Kruskal-Wallis test *p < 0.05, **p < 0.01.

Activity propagation within astrocytic networks is known to be driven by neuromodulatory signals such as NE released onto cortical circuits during awakeness and in response to sensory inputs^28^. NE-receptor agonist phenylephrine (PHE) induced Ca^2+^ surges in S1 astrocytes (**Fig. 6c**) that were blocked by the ɑ_1_-adrenergic receptors antagonist prazosin (200 nM). However, in contrast to the responses evoked by Glut or GABA, PHE elicited distinct patterns of Ca^2+^ propagation when applied to astrocytes within L2/3, L4, or L5 domains (**Fig. 6d**). Notably, activation of L2/3 astrocytes triggered an orthogonal Ca^2+^ propagation reaching up to 600 µm from the stimulation point, that is L5b (**Fig. 6d-f**). Detailed analysis, considering the signal spread in eight different directions and the strength of the vector sum, showed strong directionality of L2/3-derived propagation towards L5 (**Fig. 6f**). This preferential direction, although varying in strength (*i.e.* size of the vector sum), consistently exhibited an orientation angle within 236-297°. Also, the propagation distance was greater if stimulation was applied on astrocytes located deeper within L2/3 (459.95 ± 54.8 µm; n = 12) when compared to stimulation more superficial (288.89 ± 38.02 µm; n = 3, p = 0.027). Such mesoscale propagation was not observed after stimulation of L4 or L5 astrocytes (**Fig. 6g-j**). In these cases, PHE puffs elicited Ca^2+^ signals restricted to the layer domain, even though spread tended to be vertical as shown by the anisotropic coupling across layers (L2/3 0.87 ± 0.045; L4 0.92 ± 0.02; L5 0.99 ± 0.02, one-way ANOVA L2/3 x L5 p = 0.03). Additionally, the velocity of the propagated Ca^2+^ wave was ∼2.5-time faster after activation of L2/3 than in L4 and L5 astrocytes (L2/3: 194.64 ± 29.3 μm/sec; L4: 75.27 ± 11.65 μm/sec; L5: 78.02 ± 8.39 μm/sec, one-way ANOVA, p = 0.0008), indicating intrinsic heterogeneity of the connected astrocytic network. These findings were further corroborated by using astrocyte-targeted photoconversion of the CaMPARI indicator expressed in S1 astrocytes by the viral vector AAV2/9-GFAP-CaMPARI^29^ (**Extended Data Fig. 9**). Concomitant local activation of astrocytes and blue light (405 nm) were used to irreversibly photoconvert the green fluorophore to red, thereby “marking” the activated astrocytic network within the S1 column. As before, L2/3 astrocytes activation led to a vertical network from the stimulation point to infragranular layers, while L5 activation induced local activation. These observations identify a preferential route for astrocytic calcium spread from superficial to deep layers and suggest a potential substrate for astrocytic modulation of translaminar responses.

### Pharmacological sensitivity of vertical astrocytic calcium spread

Next, we examined which signalling pathways might contribute to the vertical spread of PHE-evoked Ca²⁺ activity. First, we examined the functional gap junction (GJ)-mediated transmission by recording PHE-induced Ca²⁺ signals in the presence of the selective Cx43 inhibitor GAP19 (0.1 mM) and the pan-GJ blocker carbenoxolone (CBX, 100 µM) (**Fig. 7a**). In the presence of GJ-blockers, PHE stimulation of L2/3 astrocytes exhibited decreased vertical Ca²⁺ spread compared to control conditions (control 425.7 ± 47.7 µm, GJ-blockers 109.1 ± 21.3 µm; p < 0.001), while a tendency was observed when stimulating L5 astrocytes (control 134.6 ± 26.7 µm and GJ-blockers 45.53 ± 25.09 µm; p = 0.052, **Fig. 7b,c**). These results indicate that the L2/3-induced vertical network is, in part, mediated by GJs. The contribution of paracrine signaling via ATP release in the astrocyte connectivity was also evaluated by blocking purinergic receptors (PyR) with suramin (100 µM, **Fig. 7d**). PyR blockade led to a 4.82-fold reduction in Ca²⁺ propagation following L2/3 stimulation (control: 425.7 ± 47.58 µm; suramin: 88.3 ± 16 µm, p < 0.0001), but had no effect on L5 spread (control: 134.6 ± 26.74 µm; suramin: 191.3 ± 53.3 µm, p = 0.1713). Therefore, long-distance propagation along the astrocytic vertical axis is driven by both GJ- and paracrine-dependent pathways, while restricted astrocyte network within local domains is driven mostly by GJ-mediated connectivity, corroborating findings in astrocyte culture^30^.

**Figure 7:**
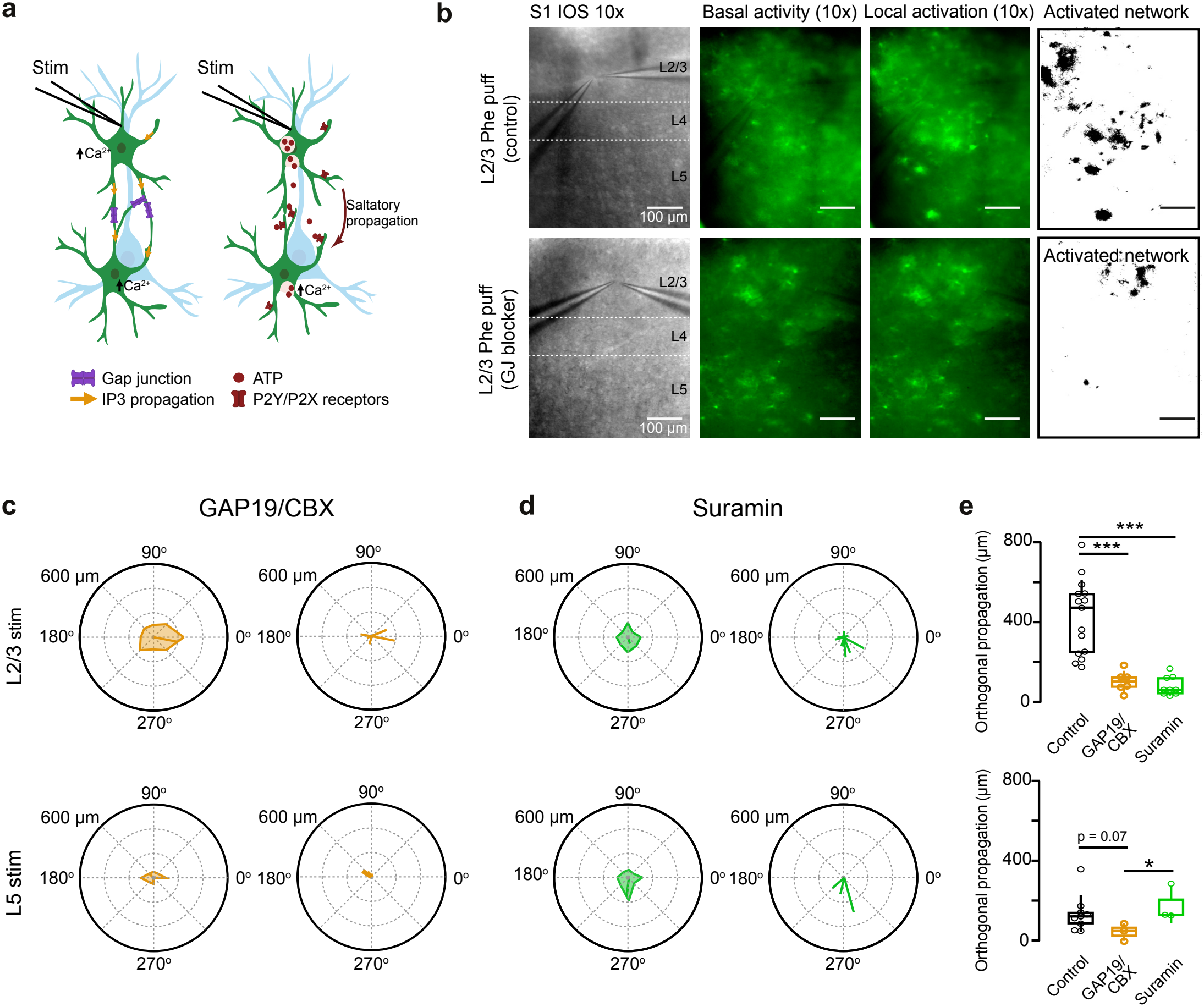
Contribution of gap junctions and autocrine signaling to astrocytic Ca²⁺ spread. a, Schematic of the studied mechanisms, gap junction coupling and autocrine-ATP propagation, used by astrocytes to form a connected network. **b,** Representative images of Ca2+ network following stimulation of L2/3 astrocytes with Phe under control conditions (top) and after cocktail bath application of GAP19 (0.1 mM) and carbenoxolone (CBX, 100 µM). Basal activity, locally activated astrocytes and activated network are shown. **c,** Polar plot denoting spread of Ca^2+^ activity from the stimulation point towards 8 different directions and the vector sum in the presence of GAP19/CBX. L2/3 top and L5 bottom. **d,** Polar plot denoting spread of Ca^2+^ activity from the stimulation point towards 8 different directions and the vector sum in the presence of suramin (100 µM). L2/3 top and L5 bottom. **e,** Orthogonal propagation of Ca^2+^ activity measured after astrocyte stimulation with Phe in control (black), in the presence of GAP19/CBX (brown) or suramin (green). L2/3 top and L5 bottom. (L2/3: Control: 15 cells from 5 mice, GAP19/CBX: 6 cells from 3 mice; suramin: 9 cells from 3 mice; L5: Control: 9 cells from 4 mice, GAP19/CBX: 3 cells from 3 mice, suramin: 3 cells from 3 mice). Data are presented as mean ± SEM. One-way ANOVA followed by Tukey´s post hoc test (L2/3) or Kruskal-Wallis followed by Dunn´s post-hoc test (L5). *p < 0.05, **p < 0.01, ***p < 0.001.

### Chemogenetic astrocyte perturbation reduces the spread of calcium activity

Having established that astrocytic propagation across the cortical column depends on GJ-mediated connectivity, we next asked whether the elevation of intracellular Ca²⁺ induced by Gfap-Gq-DREADD activation could disrupt this network organization. This hypothesis is based on findings showing that connexin permeability is highly Ca²⁺-dependent, and that increases in intracellular Ca²⁺ promote conformational changes that reduce gap junction coupling^31–34^. To test this, we co-expressed Gq-DREADDs and the cytosolic Ca²⁺ indicator *cyto*-GCaMP6f in S1 HLCx astrocytes to track their activation patterns following sensory stimulation (**Extended Data Fig. 10a,b**). *In vivo* two-photon imaging from L2/3 astrocytes showed that contralateral hindlimb stimulation evoked Ca²⁺ surges that propagated broadly in a wave-like manner across the network (**Extended Data Fig. 10c,d)**. Following CNO, evoked Ca²⁺ activity in the same area appeared as isolated patches rather than a propagative wave, indicating that astrocyte perturbation reduced the coordinated evoked Ca²⁺ activity. Such network decoupling was also observed in S1 HLCx brain slices where Ca^2+^ propagation across cortical layers after L2/3 PHE stimulation was drastically reduced after chemogenetic activation of astrocytes (**Extended Data Fig. 10e-g**). Therefore, increasing astrocytic Ca²⁺ functionally disrupts astrocyte network connectivity in vivo and ex vivo, providing a mechanistic basis for the impaired interlaminar information transfer observed following chemogenetic activation.

## DISCUSSION

How does a sensory circuit ensure that only the appropriate neurons, carrying the correct modality signal, are recruited into a sensory representation? Here, we identify astrocytes as an anatomically organized network that sustains this computation. Perturbing astrocyte activity dynamics impaired modality-specific representations in S1 by delaying translaminar information flow, and destabilizing the selective recruitment of L5 neuronal ensembles. As a result, sensory ensembles lost their specificity by incorporating neurons associated with other modalities, and acquired the capacity to influence behaviors beyond their original sensory domain. These observations place astrocytic networks alongside neuronal circuit mechanisms that constrain the fidelity of sensory representations across cortical processing stages.

Current models of ensemble coding identify recurrent connectivity, synaptic plasticity, and intrinsic excitability as determinants of ensemble formation and stability^35,36^. Here, we extend this framework by identifying astrocytes as regulators of ensemble recruitment. By tracking ensemble membership in vivo and sensory identity before and after chemogenetic astrocyte perturbation, we found that astrocytes constrain neuronal units integrated into modality-specific circuits. Under physiological conditions, tactile ensembles were stable, modality-specific, and behaviourally effective, as demonstrated by our optotagging-reactivation of trapped tactile ensembles, which enhanced tactile detection without affecting thermal responses. Perturbation of astrocytic activity altered this organization. Neurons previously recruited by tactile stimulation were excluded from the ensemble, whereas unimodal thermal neurons became incorporated, resulting in a marked reconfiguration of ensemble composition. Notably, reactivation of these reorganized ensembles reduced response latency to temperature, consistent with prior studies showing that tactile inputs facilitate thermal perception^37^. In contrast, reactivation failed to enhance tactile responsiveness, indicating that touch is particularly sensitive to reductions in ensemble integrity, such that the loss of even a subset of ensemble members may disrupt the collective dynamics required for accurate encoding of this modality, as previously described^38^. A potential explanation is that astrocytic perturbation modifies cortical excitability. Indeed, Gq-DREADDs in astrocytes depolarizes cortical neurons and increases background activity^15^ which could alter neuronal recruitment thresholds and thereby reshape ensemble composition^35^. However, the observation that astrocyte perturbation altered sensory representations in L5 while largely sparing L2/3 ensemble organization argues against this possibility and indicates that sensory inputs continue to reach and be encoded within these local circuits despite astrocyte perturbation. Therefore, the failure likely occurs at the stage at which appropriate L5 neurons must be recruited to transform the sensory representations into cortical output capable of driving behaviour, that is, within the translaminar information flow^20,39^.

In the canonical model, thalamocortical drive arrives in L4 and is relayed through L2/3 before engaging L5 output neurons^40^. A key function of this L2/3→L5 pathway is to ensure the selective recruitment of neuronal populations that transform sensory representations into perception and behaviour^11,12^. Our data suggest that astrocyte perturbation disrupts this process by weakening the efficacy of translaminar communication. Specifically, CSD analysis revealed that astrocyte perturbation tends to reduce supragranular sink, that is, the strength of excitatory synaptic drive onto local L2/3 neurons and the apical dendrites of L5 pyramidal cells. Such reductions impair spatial and temporal summation within dendritic arbor and reduce the generation of dendritic spikes, active computational events that amplify and gate the transfer of sensory information to the soma^41^. Importantly, this mechanism predicts disruption in the recruitment of downstream L5 neurons without altering the sensory representation itself within L2/3. Several lines of evidence in our study support this interpretation. First, Granger Causality analysis revealed weaker directional coupling from L2/3 to L5 following astrocyte perturbation; second, current source density profiles showed delayed L5 sensory-evoked response; and finally, whole-cell recordings from L5 pyramidal neurons confirmed increased EPSC onset latency and slowed kinetics. Together, these findings indicate a reduction in the efficiency of supragranular synaptic drive and consequent impairment of translaminar information flow. In fact, the delayed EPSC in L5 neurons in our patch clamp recordings is functionally significant as even small delays in dendritic integration profoundly affect spike timing precision and can shift neurons across or below the threshold for ensemble co-activation^42,43^.

One potential mechanism may involve the modulation of NMDA receptors. Prior studies showed that astrocyte release of d-serine, a co-agonist of NMDA receptors, facilitates dendritic integration in CA1 pyramidal neurons^13^ and modulates spike timing plasticity at L2/3 synapses^44^. Astrocytic d-serine is released to the extracellular space through connexin hemichannels^45^, whose conductance is decreased by [Ca^2+^]_i_ elevation^31,34^. Therefore, it is possible that astrocytic Gq-DREADD modulates NMDA transmission by affecting the level of extracellular d-serine and therefore negatively impacting dendritic integration. Although this mechanism remains to be directly tested, it provides a plausible link between astrocyte and the translaminar computations required for the selective recruitment of sensory ensembles.

The interference in the spike timing also explains the results in texture surface discrimination where spatial and temporal coding is needed. Fine texture discrimination depends strongly on temporal precision and the integration of subtle stimulus features across S1 neuronal populations^42,46,47^. By contrast, coarse textures (that operate based on the amount of information and less in the timing) evoke more robust activity patterns that may be less vulnerable to perturbations in interlaminar coordination^48^. The selective impairment of fine-texture encoding following astrocyte perturbation suggests that the operational contribution of astrocytic networks to ensemble identity is greatest under high-precision coding demands, that is, near sensory threshold, during discrimination of perceptually similar stimuli, or whenever the sensory computation relies on the temporal structure rather than on the rate code of population activity.

The ability of astrocytes to influence translaminar flow may be enhanced by their unique network organization. We found that astrocytic activity propagates preferentially along the vertical axis of the S1 column, forming a functional pathway linking superficial and deep layers. This propagation emerged by noradrenergic activation and differed from the spatially restricted glutamate- or GABA-evoked responses. Whereas both neurotransmitters convey information about the incoming inputs and support the localized activity patterns of sensory processing^49^, noradrenergic signalling conveys information related to behavioural state and arousal. Consistent with this distinction, NE stimulation of L2/3 astrocytes generated a mesoscopic travelling wave extending up to 600 μm toward L5b. Neither L4 nor L5 astrocyte stimulation reproduced this pattern. This selective propagation suggests the existence of specialized astrocytes that dynamically couple superficial and deep cortical layers according to behavioural state, thereby regulating the fidelity of translaminar flow and sensory coding^50^. In this scenario, enhanced noradrenergic tone may strengthen astrocytic coupling to improve coding during heightened arousal. It is also worth noting that the L2/3-L5 astrocytic network may represent an analogous to the human interlaminar astrocytes (ILAs), whose long processes extend perpendicular from the pia into deeper cortical layers^51^ and are thought to facilitate communication and coordinate activity between spatially separated circuits. Therefore, in both rodents and humans, astrocytic nets envisage the modulation of large scale networks likely to influence the transfer and the processing of information across circuits.

Based on these findings, a key question arises: why does L2/3 astrocyte stimulation propagate activity to L5, while the reverse is not observed? One possibility is that L2/3 astrocytes generate higher quantities of Ca^2+^-mobilizing second messengers (*e.g.* IP3) thereby sustaining long-range propagation^34^. Alternatively, this asymmetry may reflect layer-specific anatomical and molecular specialization. L2/3 astrocytes display a radial morphology (vertically to the pial surface), whereas L5 astrocytes elongate tangentially (horizontally relative to the pial surface)^17^, which could potentiate downward propagation while constraining activity in L5. Moreover, astrocyte clones (i.e. siblings) can span cortical layers in a vertical arrangement, often extending from from L2/3 to L5a^18,19^ and transcriptomic studies have identified molecularly distinct astrocyte clusters that either span multiple layers (L2/3 to L5) or are restricted to individual layers (L5 or L6)^31^. Another possibility is that layer-specific differences in Ca²⁺ buffering and homeostatic regulation contribute to the observed directionality. Because mitochondrial buffering is a key determinant of astrocytic Ca²⁺ wave termination^34,52^, enhanced buffering or clearance mechanisms in L5 astrocytes could limit the spread of incoming signals or preferentially confine activity initiated within L5. Nonetheless, direct evidence for differential buffering capacity between L2/3 and L5 astrocytes is currently lacking.

Our results demonstrate that, through a connected network, cortical astrocytes regulate information routing across circuits, corroborating recent findings^53^. The aim of this connectivity is to shape the structure and stability of sensory representations in L5. We propose that astrocyte network dysfunction removes constraints on ensemble recruitment, allowing cross-modal incorporation and aberrant sensory representations. This mechanism may contribute to neurological disorders in which sensory discrimination is impaired and modality-specific ensemble boundaries are disrupted. In neuropathic pain, tactile inputs acquire nociceptive meaning through maladaptive central reorganization^3^, and astrocyte activation is an early and persistent feature of this process^54^. In ASD, sensory hypersensitivity has been linked to impaired cortical sensory segregation^1,2^. Moreover, disruption of astrocyte GJ coupling has been reported in temporal lobe epilepsy, Alzheimer’s disease, and traumatic brain injury, where aberrant sensory processing is a recurring clinical feature^16^. Therefore, our results extend the role of astrocytes to mesoscale regulation of cortical information flow, establishing glial networks as a fundamental component of the circuitry underlying sensory discrimination.

## Methods

### Animals

Experiments were approved by the Ethical Committee for Animal Research at the Hospital Nacional de Parapléjicos (Toledo, Spain, 54-OH/2018) and carried out in accordance with the ARRIVE guidelines, the International Council for Laboratory Animal Science and the European Union 2010/63/EU Guidelines. Male and female (2-6 months, 20-40-g) C57BL6/J (JAX:000664), C57BL6/NJ (JAX:005304) and Fos2A-iCreER (JAX:030323) adult mice were used. Animals were group-housed in a controlled temperature environment under a 12 h light/dark cycle, with access to food and water *ad libitum*. All efforts were made to minimize the number of animals used and their suffering and to apply the 3Rs regulation.

### Virus injections

The following constructs were used: AAV5-GFAP-hM3D(Gq)-mCherry (2 x 10^13^ GC/ml); AAV9-CamKII-GCaMP6f-WPRE-SV40 (3.1 x 10^13^ GC/ml); AAV2-gfaABC1D-CAMPARI (1.05 × 10^13^ GC/ml); AAV5-EF1a-double floxed-hChR2(H134R)-mCherry-WPRE-HGHpA (2 x 10^13^ GC/ml); AAV5-gfaABC1D-cyto-GCaMP6f (1.9 x 10^13^ GC/ml); AAV9-FLEX-tdTomato (3.1 x 10^13^ GC/ml). Mice were anesthetized with isoflurane (3% in 1.2 liters O_2_/min for induction; 1.2-2% in 0.8 liters O_2_/min for maintenance) and placed in a stereotaxic frame (SR-6M-HT Narishige Scientific Instruments) with body temperature kept at 36.5 °C using a homoeothermic blanket (Cibertec SL, Madrid). Eyes were covered with eye gel (Dechra) and 2% lidocaine solution was applied subcutaneously into the scalp. After exposing the skull with a little skin incision, a small craniotomy (1 x 1 mm) was performed with a micro drill (0.5 mm tip) over the desired region. Virus injections (500-600 nl, 50 nl/min) were performed using a fixed needle 32-gauge Hamilton syringe (beveled tip) attached to a Nanoliter 2000 Injector (World Precision Instruments, FL, USA). For *in vivo* miniaturized microscopy imaging, viral constructs were unilaterally injected at two adjacent sites flanking the HLCx region (AP -0.2 and ML 1.5 mm, AP -0.8 and ML 1.5 mm; both at DV -0.9, -0.65 and -0.35 mm). For optogenetic experiments, vectors were unilaterally injected at AP -0.8, ML 1.5 and DV -0.9, -0.65 and -0.35 mm. For *ex vivo* imaging, vectors were bilaterally injected at AP -0.8, ML 1.5 and DV -0.9, -0.65 and -0.35 mm (Paxinos and Franklin 2019). For behavioral texture discrimination, vectors were bilaterally injected at both the FLCx (AP -0.2 and ML 1.8 mm) and HLCx coordinate (AP -0.8 and ML 1.8 mm), at DV -0.9, -0.65 and -0.35 mm. After each injection, the pipette was held in place for 10 min prior to retraction to prevent viral leakage, then removed and skin sutured using absorbable sutures. Mice were treated with enrofloxacin (7.5 mg/Kg s.c.) and meloxicam (1 mg/Kg s.c.) for 3 days and stabled for 3-5 weeks for optimal virus expression. *Post-hoc* validation of effector expression was performed in all animals.

### GRIN lens implantation

One week after the viral injection, mice underwent a prism gradient index (GRIN) lens (1 x 4 mm) implantation surgery. Anaesthesia and animal preparation was performed as described in Virus Injections. Once the skull was exposed, the periosteum was removed from the cranial surface, and the skull was thoroughly cleaned until dry. Superficial grooves were made in the skull with a surgical blade to facilitate cement adhesion. A 1.8 mm cranial window was then performed with a trephine with a side opening (micro drill 1.8 mm tip diameter) using the viral injection site as reference (AP -0.8, ML 1.5 mm). Subsequently, a dissective knife (F.S.T. 10055-12) connected to a stereotaxic micromanipulator (SM-15, Narishige, Japan) controlled by a MO-10 oil hydraulic micromanipulator (Narishige, Japan) was placed in the middle-edge of the craniotomy, lowered -1.1 mm DV and a transverse cut from edge to edge performed just in the line of the injection site. The exposed cortex was maintained moisturized with saline solution. The prism GRIN lens attached to the holder was slowly lowered into the incision point with the hydraulic micromanipulator to a depth of -1.1 mm DV. Once the lens was in place, C&B-metabond (Parkell, Inc) was used to seal and completely cover the lens assembly with the baseplate of the GRIN lens until a complete cone was formed. Enrofloxacin (7.5 mg/Kg s.c.) and meloxicam (1 mg/Kg s.c.) were administered for 4 days after surgery. *Post hoc* validation of GRIN lenses position and depth implantation were assessed in all animals and only imaging data from correctly implanted lenses were used for analysis.

### Paw texture discrimination test

Mice underwent an habituation protocol during the 3 days preceding testing. Each animal was placed individually in a 42 × 42 cm plexiglass box and allowed to freely explore the arena for 1 hour per day. No texture was presented during habituation. For animals used in miniscope imaging experiments, habituation was performed with a demo microendoscope attached. On the day of the experiment, the real microendoscope was attached 5–10 minutes before starting the recording. In this case, the arena was divided in two equal compartments using the finest (440-grit) and coarsest (40-grit) sandpaper. Animal behavior was monitored using a top-mounted camera positioned 50 cm above the cage floor and synchronized with the nVista acquisition system to allow alignment of texture transition and Ca^2+^ activity. To minimize potential photobleaching and overheating during imaging sessions, three 3-min recording periods separated by 3-min intervals were acquired.

For behavioral texture discrimination experiments, the arena was divided into four quadrants, each covered with a different sandpaper texture (440-, 180-, 80-, or 40-grit), adapted from previous studies^55^. Mice were placed in the center of the arena and allowed to freely move for 30 minutes. Exploratory behaviour was monitored using a VersaMax Animal Activity Monitoring System (AccuScan Instruments, Columbus, OH, USA), which uses infrared photocell emitters and detectors to accurately record movement. The next day, the positions of sandpaper quadrants were shuffled to prevent location-based texture learning. Mice were then injected intraperitoneally (i.p.) with clozapine-N-oxide (CNO; 3 mg/kg) and one hour later reintroduced into the arena for behavioral testing. The time spent in each quadrant was calculated as a percentage of the total time and compared against the chance level for each quadrant (that is, 25 %). Only the final 20 minutes of the recording sessions were used for analysis to avoid the exploratory behaviour during the first 10 minutes.

### Microendoscope imaging acquisition

Three weeks after the lens implantation, optical settings for *in vivo* imaging were adjusted prior to experiments. For that, mice were manually restrained and the microendoscope (nVista3, Inscopix) coupled to the data acquisition box (nVista DAQ box) was attached onto the lens assembly at the animal´s head. Illumination power and sensor gain were chosen based on the best relative fluorescence signal using the Inscopix Data Acquisition Software. Then, the focusing plane of the microendoscope was adjusted over the entire working distance to choose the plane with best resolution, which was usually between 300-600 µm. Neuronal imaging data was acquired at 30 frames per second (30 Hz) with an exposure time of 33.24 ms at a gain of 3.6 LED power ranging from 0.8 -1.5 %. The LED power parameters selected on the first day were used on consecutive experimental protocols for each animal (*i.e*. before and after CNO).

### Microendoscope data processing

Raw image data were processed by using the Inscopix Data Processing Software (IDPS v1.9.5). Movies were temporally downsampled by a factor of three, spatially bandpass filtered (low cut-off: 0.005 pixels; high cut-off: 0.5 pixels), and motion-corrected using the first frame as a reference. Neuronal regions of interest (ROIs) were identified using the Constrained Nonnegative Matrix Factorization for microEndoscopic data (CNMFe) algorithm implemented in IDPS. ROIs were assigned to specific cortical layers based on *post-hoc* histological validation and layer-specific fluorescence signals. L4 was clearly identified by its position between the densely packed pyramidal neurons in L2/3 and L5. Raw fluorescence traces from each ROI were exported to IgorPro (Wavemetrics) for further analysis.

For texture discrimination, hierarchical clustering was performed on the Ca^2+^ activity profiles of individual ROIs without incorporating any information regarding texture identity or behavioral state. Clustering was based on the similarity of the mean ΔF/F responses aligned to texture transition events, using Pearson correlation coefficients as the similarity metric and agglomerative linkage for cluster construction. The optimal number of clusters was determined from dendrogram structure. To independently validate texture correlates identified by hierarchical clustering, texture preference was determined for each ROI using an event-by-event classification procedure. For each texture transition, the mean ΔF/F response during coarse- and fine-texture epochs was calculated (RC,i and RF,i, respectively). The proportion of transition events showing a stronger response to coarse or fine texture was then computed as:

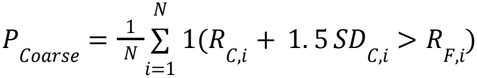

and

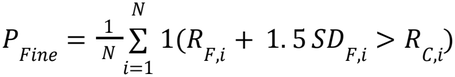

where N is the total number of texture transition events (*i*) analyzed for a given ROI, SD denotes the corresponding standard deviation and 1[⋅] denotes the indicator function, which returns 1 when the condition is satisfied and 0 otherwise. An ROI was classified as a coarse-encoding when PCoarse ≥ 0.80, indicating that responses were stronger during coarse texture epochs in at least 80% of transition events. Likewise, an ROI was classified as a fine-encoding when PFine ≥ 0.80. ROIs not meeting either criterion were classified as non-encoding. Finally, ROI classifications obtained from the event-by-event procedure were compared with their hierarchical cluster assignments. Discrepant ROIs, representing less than 5% of the dataset, were manually reviewed by examining the original ΔF/F traces and event-aligned responses and classified following their activity. To calculate the area-under-the curve (AUC), fluorescence traces from all ROIs within each cluster were aligned to texture transition events in ± 3 second window, and averaged responses were calculated separately for coarse and fine texture epochs.

### Tactile mechanical stimulation

Tactile-responsive neurons were assessed using calibrated von Frey monofilaments (UgoBasile). Prior to testing, animals were habituated to individual plexiglass chambers on an elevated wire mesh floor for 1 hour per day over 3 consecutive days. Habituation was performed with a demo microendoscope attached to familiarize animals with the recording apparatus. On the day of the experiment, animals were further habituated for 30 minutes prior testing. A 4 g von Frey filament was applied perpendicularly to the plantar surface of the hindpaw contralateral to the GRIN lens cortex. At the time of stimulation, the experimenter manually triggered a foot pedal connected to the nVista DAQ system, generating TTL timestamps that were used as an approximate reference for peri-stimulus delivery during subsequent analyses. To minimize the contribution of movement-related cortical activity, only trials with no evoked movement, indicating no paw withdrawal or observable behavioral reaction, were included in the analysis. Each stimulus was repeated 6-10 times with inter-trial intervals of 30-40 s. Stimuli were not delivered during periods of grooming, sleep, or other spontaneous behaviors that could influence cortical activity patterns.

To evaluate tactile sensitivity during optogenetic stimulation, a series of von Frey filaments of ascending force (0.016-4 g) was applied to the plantar surface of the hindpaw. Animals were habituated to the testing apparatus and to the attachment of the optical fiber patch cable for 1 h per day over 3 consecutive days before experimentation. Each filament force was presented in 10 trials. A positive response was defined as a brisk paw withdrawal, paw lifting, shaking, licking, or flinching occurring immediately after filament application. Paw lifting associated with locomotion or postural adjustments was not scored as a response. The withdrawal probability for each force was calculated as the percentage of trials eliciting a positive response. Paw withdrawal probability was calculated for each filament force as the percentage of trials that elicited a withdrawal response. Force-response curves were fitted with a Hill function, and the force close to a 50% withdrawal probability was defined as the mechanical threshold.

### Neuronal ensemble classification

Miniscope recordings were processed in IDPS as described before. After CNMFe segmentation, traces were exported to IgorPro Wavemetrics, smoothed by binomial filter and baseline-corrected. Continuous Ca^2+^ traces were then reduced to discrete representations as in^8^. First, candidate neuronal ensembles were identified by hierarchical clustering agglomerative clustering of ROI activity, using Pearson correlation as the similarity measure and complete linkage. This allowed the identification of neuronal patterns that were activated, inactivated or non-responsive by stimulus presentations. Then, membership in candidate ON and OFF ensembles was then refined by assessing the consistency of each ROI´s response across stimulus presentations using a binary signal signal from the stimulus and response window. For each ROI *i* and stimulus presentation *j*, the mean *µ_ij_* and standard deviation *σ_ij_* of the fluorescence trace were calculated over the 0.5-s interval immediately preceding stimulus onset. Each sample *F_ij_(t)* in the 1-s window following stimulus onset was coded as:

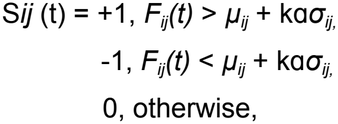

where *k* is the threshold factor for animal *ɑ*. Threshold factors typically ranged from 0.8 and 1.1, and the same factor was applied in the control and post-CNO conditions for each animal. Each trial was classified as ON when the number of +1 samples exceeded the number of -1 samples, OFF when the reverse was true, mixed when the two counts were equal and nonzero, and unresponsive when both counts were zero. For each ROI, the fraction of trials matching the response class c of its candidate ensemble was calculated as:

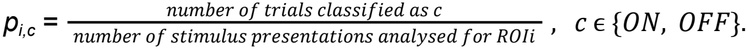

An ROI was retained as a member of its candidate ensemble if it exhibited the corresponding response in at least 80% of stimulus presentations (*p_i,c_* ≥ 0.8) Stimulus-aligned fluorescence traces were visually inspected to resolve mixed responses. ROIs that did not meet the classification criterion were classified as NON. Ensemble identity was determined independently for each animal and validated by comparing real behavior-aligned activity to shuffled controls to ensure that ensemble activation reflected coordinated sensory encoding rather than random fluctuations.

To quantify the spatial extent of tactile ensembles, we mapped ON units that met the co-activation criterion described above. We extracted their *x–y* coordinates from the CNMF-E spatial footprints and computed pairwise Euclidean distances in the calibrated imaging plane. Based on previous analysis of ensemble membership and distance^56^, we imposed a maximum pairwise distance of 150 µm, such that every pair of neurons within an ensemble was separated by ≤150 µm. Ensemble area was measured in the imaging plane (µm²) as the area outlined by the units within the specified distance.

### Activity-dependent neuronal tagging (fosTRAP2)

Fos-2A-iCreERT2 mice were placed on an elevated mesh floor and subjected to Von Frey stimulation (4 g filament; approximately 1 Hz) of the contralateral hindpaw for 5 minutes. One hour before the tactile stimulation, 4-hydroxytamoxifen (4-OHT; 50 mg/kg; dissolved 1:4 in ethanol:corn oil) was i.p. administered to induce Cre-mediated recombination in Fos-expressing neurons. For experiments involving astrocyte perturbation (Gq-DREADD group), clozapine-N-oxide (CNO; 3 mg/kg, i.p.) was administered together with 4-OHT before the tagging session to allow for DREADD-mediated astrocyte activation. After tagging, animals were housed individually for at least 2 weeks to allow for maximal ChR2 (or tdTomato) expression before optogenetic reactivation experiments. *Post-hoc* validation of tagging efficiency was performed by immunofluorescence.

### Optic fiber implantation and optostimulation

Optical fiber (200 μm core diameter, 0.22 NA; Doric Lenses) was chronically implanted at the hindlimb somatosensory cortex (HLCx, AP −0.8 mm, ML +1.5 mm, DV -0.5 mm) one week after viral injection. A stainless-steel anchor screw (1 x 2 mm) was placed approximately 4 mm from the implantation site. The fiber ferrule was secured to the skull using dental cement (C&B Metabond), and protected with a dust cap between experimental sessions. For optogenetic stimulation, a 473-nm LED (Thorlabs) delivered trains of light pulses at 10 Hz (10 ms pulse width, 5 s train duration), with an output power of 5-10 mW measured at the fiber tip. During tactile and thermal sensitivity testing, optical stimulation was applied once per minute simultaneously to the sensory stimulation and repeated until completion of the session. During behavioral assessment, light-on and light-OFF trials were presented in an interleaved manner, with a minimum interval of 5 min between repeated presentations of the same von Frey filament or thermal stimulation.

### Thermal sensitivity assessment

Thermal responsiveness was assessed using the Hargreaves plantar test apparatus (IITC Life Science Inc.). Prior to testing, animals were habituated to the apparatus for 1 hour per day over 3 consecutive days. Habituation was performed with a demo microendoscope or optical fiber attached. On the day of the experiment, mice were placed in individual plexiglass chambers on a glass surface and allowed to habituate for 30 minutes. An infrared radiant heat source set to 50% active intensity was focused on the plantar surface of the hindpaw. Paw withdrawal latency (PWL) was automatically recorded with a cutoff time of 20 seconds to prevent tissue damage. Five trials per paw were recorded with a minimum inter-trial interval of 5 minutes between measurements from the same paw. Maximum and minimum PWL readings were rejected for analysis and the three middle measurements were averaged per animal to obtain the tactile threshold.

### *In vivo* electrophysiology recordings

In vivo electrophysiology was performed as described in^57^. Mice were anesthetized and placed on a stereotaxic as described above. Craniotomy was then performed over the right HLCx (ML 1.3 to 1.8 mm, AP -0.3 to -0.8 mm) and extracellular recordings obtained using a linear vertical array of 32 iridium contacts with diameter 177 µm^2^ spaced at 50 µm (impedance 1-4 MΩ at 1 kHz; NeuroNexus Technologies Inc., US). The array was slowly introduced (1-2 µm/s) perpendicular to the cortical surface and the ground electrode placed in a screw fixed behind the lambda. The reference electrode was built in the vertical probe, 0.5 mm above the most superficial recording site and outside the cortex (diameter 4200 µm^2^). HLCx coordinate was verified by visual inspection of neuronal activity in response to tactile stimulation of contralateral hindlimb with a cotton swab. Recording protocol started 30-60 min after the end of the insertion to allow recovery of cortical activity. Peripheral electrical stimulation (0.2-5 mA, 0.2 ms at 0.5 Hz) was performed using bipolar electrodes subcutaneously placed in each side of the contralateral hindlimb wrist. In hM3Dq^(+)^-mice, after recording of control conditions, mice received intraperitoneal (i.p.) injection of Clozapine N-Oxide (CNO, 3 mg/kg) and one hour later the experimental protocol was repeated^15^. Electrophysiological recordings were continuously acquired during and after CNO injection to confirm their stability and to keep track of the same neuronal population. Recordings were converted into digital data at a 40 kHz sampling rate, with 16–bit quantization by an OmniPlex System controlled by OmniPlex Server and PlexControl software (Plexon Inc, Texas, USA). After recordings, the electrode was removed, soaked in Chicago Sky Blue and lowered again to ensure correct localization.

### *In vivo* electrophysiology analysis

Local field potential (LFP) signals were offline filtered using a low-frequency band, raw in Spike2 v7 (Cambridge Electronics Design, Cambridge, UK). Sensory evoked potentials (SEPs) were determined as changes in the LFP in a fast time window following stimulation (5-25 ms) by averaging 50-100 stimuli and measuring the maximum amplitude (in mV) to negative peak. Only SEPs occurring during down-states were used. To isolate down-states, the UP&DOWN_detection script from Spike2.v7 was used to identify up-state moments based on LFP amplitude and duration. SEP magnitudes were defined as the average of responses from all electrodes within the same layer according to depth: L2/3: 150-350 µm, L4: 400-550 µm, L5: 600-850 µm, L6: 900-1100 µm). Visual inspection of the neuronal firing pattern was performed to confirm layering and corrected if needed. One-dimensional current-source density (CSD) profiles were generated by computing the second spatial derivative of the averaged sensory-evoked potentials with sinks representing extracellular current influx (i.e. depolarization of postsynaptic neurons induced by synaptic input) and sources representing efflux of positive charges within the cortical column^24^. The onset and peak of CSD sinks for each cortical layer were determined from the averaged sink profiles within the corresponding channels of that layer.

Averaged CSD profiles were also used to perform the Multivariate conditional causality in the time-domain (Granger causality, GC) by using the MVGC MATLAB toolbox version 1.3^58^. This procedure was performed individually for each animal, both before and after the disruption of astrocyte activity, yielding one time series per layer and condition that was subsequently used for GC estimation. The analysis implements both standard vector autoregressive (VAR)-based inference and a more efficient state-space method for GC estimation. Briefly, unconditional GC assumes two time series (X, Y) and tests whether the past of Y improves the prediction of X beyond the past of X alone, by comparing full and reduced VAR models. Conditional GC extends this framework by incorporating additional time series (Z) into the regression models to avoid spurious causal dependencies due to common drivers. In practice, CSD traces were first differentiated to ensure stationarity and tested with the Augmented Dickey–Fuller test. The optimal VAR model order was estimated using the Akaike Information Criterion (AIC), and parameters were derived with the multivariate extensions of the Durbin recursion (LWR algorithm). Residual covariance matrices from both full and reduced models were used to compute conditional GC values as the log ratio of residual variances. For state-space estimation, the MVGC toolbox computes GC directly from autoregressive state-space representations, offering improved numerical stability and accuracy

### Brain slice

Animals were anesthetized with pentobarbital (150 mg·kg^-1^, i.p.) and perfused with ice-cold modified artificial cerebrospinal fluid (NMDG-HEPES) containing (in mM): 93 NMDG-HEPES, 2.5 KCl, 1.2 NaH_2_PO_4_, 30 NaHCO_3_, 20 HEPES, 25 Glucose, 5 Sodium Ascorbate, 2 Thiourea, 3 Sodium Pyruvate, pH 7.4 (305-310 mOsm) and gassed with 95% O_2_/5% CO_2_. After perfusion, animals were decapitated, brains were quickly removed and placed in ice-cold NMDG-HEPES. Brain was then glued on the brainstem part and 300 μm coronal slices obtained with a Leica VT1200S vibratome. Slices were immediately transferred to a recovery solution (NMDG-HEPES at 35-37° C, 2-5 min) and then to gassed artificial cerebrospinal fluid (ACSF) containing (in mM): 124 NaCl, 2.6 KCl, 1.25 KHP_2_O_4_, 2 MgSO_4_, 26

NaHCO_3_, 2 CaCl_2_, 10 glucose, 0.4 ascorbic acid, pH 7.2, 305-310 mOsm, at room temperature (21-24° C) for at least 1h. Slices were then transferred to an immersion recording chamber and superfused with gassed ACSF in an epifluorescence Olympus BX51WI microscope with an

ACSF flow of 2 mL/min (Minipuls 3, Gilson). The temperature of the recording chamber was maintained to 32° C (Single Channel Heater Controller, Model TC-324B).

### Patch clamp recordings

Whole-cell voltage-clamp recordings in brain slices were obtained from pyramidal neurons located in layer 5 of the somatosensory cortex, identified using a 10x objective under infrared differential interference contrast microscopy using a Nikon Eclipse E600FN microscope (Tokyo, Japan). Note that this dataset was obtained in a previously published study^27^, but the EPSC latency and time-to-peak parameters were for the first time analysed for the present work. A 40x water-immersion objective was used for patching cells. Patch electrodes (3–10 MΩ) were filled with an intracellular solution containing (in mM): 135 K-gluconate, 10 KCl, 10 HEPES, 1 MgCl₂, and 2 Na₂-ATP, adjusted to pH 7.3. Recordings were performed using PC-ONE amplifiers (Dagan Instruments, Minneapolis, MN), with cells voltage-clamped at −70 mV. Fast and slow capacitances were neutralized and series resistance was compensated by approximately 70%. Series and input resistances were monitored throughout the recording using −5-mV voltage pulses. Recordings were accepted only when series and input resistances and other electrophysiological parameters remained stable, with variations not exceeding 20%. Signals were filtered at 1 kHz, digitized at 10 kHz through a DigiData 1322A interface, and acquired using pCLAMP 10.3 software (Molecular Devices, San Jose, CA). Excitatory postsynaptic currents (EPSCs) in L5 pyramidal neurons were evoked by bipolar electrical stimulation of layer 2/3. Stimulation was delivered through ACSF-filled theta-glass electrodes with a tip diameter of 2–5 μm, connected to an S-900 stimulator through an isolation unit. Paired stimuli (1-ms duration, 50-ms interstimulus interval) were delivered continuously at 0.33 Hz. To pharmacologically isolate excitatory synaptic currents, picrotoxin (50 μM) and CGP5462 (1 μM) were included in the extracellular solution to block GABA_A_ and GABA_B_ receptors, respectively. After establishing a stable baseline of evoked EPSCs, astrocytic Gfap-hM3D(Gq)-DREADDs were activated by local application of clozapine-N-oxide (CNO, 1 mM) with a micropipette positioned 100–150 μm from the recorded L5 neuron, and CNO was delivered as a 5-s pressure pulse (PMI-100 DAGAN, Minneapolis, MN). Tissue movement associated with pressure application was monitored and confirmed to be absent. EPSC onset latency was calculated by fitting the response with a Boltzmann charge–voltage function and using its fourth derivative to measure the onset independent of the slope^59^. Time to peak was calculated from the time of stimulation to the maximum negative peak of the EPSC.

### Brain slice calcium imaging

Imaging was performed using 10x/0.30 or 40x/0.80 water-immersion objectives with a field of view of 734.21 x 734.21 µm^2^ or 189.47 x 189.47 µm^2^, respectively. Ca^2+^ levels in astrocytes were recorded with a ECM6900 camera (Hamamatsu Photonics) or ORCA-Fusion CMOS C14440-20UP attached to the microscope and controlled using HCImage software (Hamamatsu Photonics). Cells were illuminated with a CoolLED pE-300white fluorescent excitation system and images acquired at 2 Hz. When needed, neuronal action potentials were blocked by adding tetrodotoxin (TTX; 2 µM) to the ACSF > 10 min before imaging and remained in the circulating bath for the duration of the experiments. Evoked Ca^2+^ responses in astrocytes were induced by short puff applications (100 ms, 5 psi) of L-glutamate (1 mM, Sigma-aldrich), γ-Aminobutyric acid (GABA, 0.3 mM, TOCRIS), phenylephrine (PHE, 0.05 mM TOCRIS), or ACSF via a glass pipette (5-6 µm diameter) placed near (∼40 µm) a spontaneously active astrocyte using a micromanipulator (MP-225, Sutter Instruments). When needed, blockers were added to the ACSF + TTX bath solution and perfused for at least 10 min: carbenoxolone (CBX, 0.1 mM, Sigma-Aldrich), GAP19 (0.1 mM, Sigma-Aldrich), MPEP (0.05 mM, Sigma Aldrich), CNQX (0.01 mM, Milipore), D-AP5 (0.05 mM, TOCRIS), suramin sodium salt (0.1 mM, Sigma Aldrich), prazosin hydrochloride (0.001 mM, Sigma Aldrich), bicuculline (0.03 mM, Sigma Aldrich) and saclofen (0.2 mM, Sigma Aldrich).

Prior analysis, minor drift in the XY plane of image stacks was *post hoc* corrected using TurboReg plugin in Image J Software (US National Institute of Health). To analyze Ca^2+^ propagation across layers, consecutive ROIs of 50 μm^2^ (or 20 μm^2^ when a 40x objective was used) were defined along 8 different axes (0°, 45°, 90°, 135°, 180°, 225°, 270°, 315°) starting from the evoked astrocyte where the pipette was located. Raw fluorescence values within each ROI were then extracted and imported to IgorPro where Ca^2+^ signals were analysed using SARFIA and Neuromatic package^60^. Individual ROIs responses were then normalized as the relative change in fluorescence (ΔF/F) as follows: *ΔF/F = (F-F_0_)/F_0_*, where *F* is the fluorescence value at the time and *F_0_* is the baseline fluorescence. Traces were then smoothed by binomial Gaussian filtering (factor of 3) and analyzed to detect activity using the first derivative trace. A threshold set at ∼1* SD of the time derivative trace was used to detect changes in fluorescence within the ROI. The spread of the Ca^2+^ activity in the eight directions was used to generate the polar plot of the propagation. The vector summation of these distances yielded a vector sum indicating the direction of the propagation, and the magnitude indicating the strength of the tuning. Orthogonal vertical spread was calculated as the sum of the propagative wave in Y.

### CaMPARI photoconversion imaging

Activity-dependent photoconversion imaging was performed as in^29^. Coronal brain slices (300 μm) were prepared as described above and transferred to a recording chamber continuously perfused with ACSF (2 ml/min, 32°C) with tetrodotoxin (TTX; 2 μM). Slices expressing AAV2-gfaABC1D-CaMPARI were subjected to PHE (0.05 MM) application (100-ms, 5 psi, via a glass pipette positioned ∼50 μm from the region of interest) to drive astrocytic calcium elevations, coincident with blue illumination (405 nm LED, 5 mW/mm^2^, 30-s continuous exposure) to induce photoconversion. Immediately following photoconversion, epifluorescence images in the green and red channels were taken from the brain slices. The ratio of red-to-green CaMPARI fluorescence (R/G ratio) was then calculated offline in Fiji as a measure of calcium-dependent photoconversion efficiency. Baseline R/G ratios were obtained from brain slices receiving PHE puffs without blue illumination.

### *In vivo* two-photon calcium imaging

A cranial window was placed over the HLCx (AP −0.5 mm, ML +1.5 mm) at least one week prior to the first imaging session to allow for recovery and clearance of surgical inflammation. Two-photon imaging was performed using a Ti:Sapphire laser (Chameleon Ultra II, Coherent) tuned to 920 nm for excitation of GCaMP6f. Emitted fluorescence was collected through a 16x water-immersion objective (0.8 NA; Nikon). Images were acquired at a frame rate of 2–10 Hz over a 400 × 400 μm^2^ field of view. Imaging was performed in L2/3 at depths ranging from 75 to 200 μm below the pial surface. During imaging sessions, mice were lightly anesthetized with isoflurane (0.5–1% in O_2_). For experiments involving chemogenetic manipulation, CNO (3 mg/kg, i.p.) was administered 60 minutes before imaging. Sensory stimulation (3 mA, 0.2 ms, 2 Hz for 10 s) was applied using bipolar electrodes subcutaneously placed in each side of the contralateral hindlimb wrist. Ca^2+^ imaging data were analyzed offline using SARFIA in IgorPro^60^. Briefly, for each stimulus, the area of the fluorescence (ΔF/F) signal was calculated over consecutive 3-s time windows up to 40-s after stimulation. The largest area value obtained across these windows was used as a measure of network activity. In CNO-treated animals, the network area measured under baseline (pre-CNO) conditions for each animal was used as the reference value for subsequent comparisons.

### Immunofluorescence

Mice were perfused with PBS/heparin (0,1%) and PFA (4%) and brains were excised and incubated in formalin for 24 hours, then in 30% sucrose until sunk before freezing in an embedding OCT mounting media (Sakura). Then, 30 μm-thick coronal slices of frozen brains were cut with a microtome (Microm HM450) and preserved at -20 °C in OLMOS cryoprotective solution (67 mM Na_2_HPO_4_, 79 mM NaH_2_PO_4_, 30% sucrose w/v, 30% ethylene glycol v/v). For immunofluorescence staining, free floating sections were washed 3x in PBS and blocked in a PBS buffer containing 5% goat serum and 0.2% Triton X-100 for 2h. Sections were then incubated overnight at 4°C with primary antibodies. The following primary antibodies were used: chicken anti-GFP (1:1000), rabbit anti-S100β (1:500), rat anti-NeuN (1:500), and chicken anti-mCherry (1:1000). The following day, sections were washed 3x in PBS and further incubated for 2h at room temperature with the appropriate secondary antibodies: goat anti-chicken Alexa Fluor 488 (1:500), goat anti-rabbit IgG Alexa Fluor 647 (1:1000), goat anti-rat Alexa Fluor 405 (1:500); goat anti-rabbit Alexa Fluor 488 (1:1000), goat anti-Rat Alexa Fluor 405 (1:500), goat anti-chicken IgY Alexa Fluor 555 (1:1000). Then, the sections were washed 3x in PBS for 10 min and mounted on slides using small drops of mounting medium Fluoromount. Mosaic images of the entire cortical regions from GFP-expressing astrocytes or neurons were obtained using a 20x/0.80 objective in a fully motorized inverted Olympus IX83 high content and controlled by CellSens Dimension Software. Magnified images (63x/1.4 oil immersion objective; NA=1.35) were obtained using a confocal microscopy TCS SP5, equipped with a resonant scanner (Leica).

### Statistics

Animals were randomly assigned to each treatment group and experiments. No data were excluded from analysis. Individual data points were plotted wherever possible. Error bars and shaded areas in the graphs indicate the mean ± s.e.m. For all collected data the normality was first assessed using the Shapiro-Wilk test. For data sets that did not show a normal distribution, non-parametric unpaired Mann-Whitney or paired Wilcoxon signed-rank tests were used to compare two groups. The non-parametric Kruskall-Wallis tests with Dunn’s correction for multiple comparisons were used to compare multiple groups. For normally distributed population, paired or unpaired Student’s t-test was used to compare two groups, one-way ANOVA followed by Tukey’s post-hoc test when there was one factor, or two-way ANOVA followed by Tukey’s post-hoc test when there were two independent factors to compare differences between more than two groups. P values were corrected for multiple comparisons when necessary. Post-hoc tests were run only if F achieved p < 0.05 and there was no significant variance inhomogeneity. Throughout the study, the threshold for statistical significance was p < 0.05 throughout with *p < 0.05, **p < 0.01 and ***p < 0.001. Statistical analyses were performed using Statistica.Ink software (Statsoft Ibérica, Lisboa, Portugal) and GraphPad Prism (GraphPad Software, USA).

## DATA AVAILABILITY

Source data are provided with this paper.

## ACKNOWLEDGEMENTS

The authors thank members of the da Rosa laboratory at the HNP/IDISCAM for stimulating discussions throughout the course of this work, and especially Guillermina López-Bendito for insightful comments on the manuscript. The Service of Microscopy and Image Analysis and the Animal Facilities at the Hospital Nacional de Parapléjicos are acknowledged for assistance with confocal and rodent studies, respectively. During the preparation of this work, the authors used ChatGPT (OpenAI) to streamline some parts of the text. After using this tool, the authors reviewed and edited the content as needed and take full responsibility for the content.

## AUTHOR INFORMATION

### Contributions

Conceptualisation: J.M.R.

Methodology: A.M-O., M.Z., M.N., E.F-L., E.A-C., J.A., J.M.R.

Experiments: A.M-O., C-M-Q., F.N.S., A.M.B, J.M.R.

Data analysis and visualisation: A.M-O., C.M-Q., V.S-L., M.Z., A.M.B., J.M.R.

Supervision and funding acquisition: J.M.R.

Writing—original draft: J.M.R.

Writing—review & editing: all authors contributed to reading and editing of the manuscript.

### Correspondence author

Correspondence to Juliana M Rosa.

## REFERENCES

1. Cascio, C. J. et al. Perceptual and Neural Response to Affective Tactile Texture Stimulation in Adults with Autism Spectrum Disorders. Autism Res. Off. J. Int. Soc. Autism Res. 5, 231–244 (2012).

2. Green, S. A. et al. Neurobiology of Sensory Overresponsivity in Youth With Autism Spectrum Disorders. JAMA Psychiatry 72, 778–786 (2015).

3. Kuner, R. & Flor, H. Structural plasticity and reorganisation in chronic pain. Nat. Rev. Neurosci. 18, 20–30 (2017).

4. Flesher, S. N. et al. A brain-computer interface that evokes tactile sensations improves robotic arm control. Science 372, 831–836 (2021).

5. Yuste, R., Cossart, R. & Yaksi, E. Neuronal ensembles: Building blocks of neural circuits. Neuron 112, 875–892 (2024).

6. Carrillo-Reid, L., Yang, W., Bando, Y., Peterka, D. S. & Yuste, R. Imprinting and Recalling Cortical Ensembles. Science 353, 691–694 (2016).

7. Yeh, C.-I., Xing, D., Williams, P. E. & Shapley, R. M. Stimulus ensemble and cortical layer determine V1 spatial receptive fields. Proc. Natl. Acad. Sci. 106, 14652–14657 (2009).

8. Pérez-Ortega, J., Akrouh, A. & Yuste, R. Stimulus encoding by specific inactivation of cortical neurons. Nat. Commun. 15, 3192 (2024).

9. Carrillo-Reid, L. et al. Activation of the cholinergic system endows compositional properties to striatal cell assemblies. J. Neurophysiol. 101, 737–749 (2009).

10. Ayaz, A. et al. Layer-specific integration of locomotion and sensory information in mouse barrel cortex. Nat. Commun. 10, 2585 (2019).

11. Quiquempoix, M. et al. Layer 2/3 Pyramidal Neurons Control the Gain of Cortical Output. Cell Rep. 24, 2799–2807.e4 (2018).

12. Weiler, N., Wood, L., Yu, J., Solla, S. A. & Shepherd, G. M. G. Top-down laminar organization of the excitatory network in motor cortex. Nat. Neurosci. 11, 360–366 (2008).

13. Bohmbach, K. et al. An astrocytic signaling loop for frequency-dependent control of dendritic integration and spatial learning. Nat. Commun. 13, 7932 (2022).

14. Giaume, C., Naus, C. C., Sáez, J. C. & Leybaert, L. Glial Connexins and Pannexins in the Healthy and Diseased Brain. Physiol. Rev. 101, 93–145 (2021).

15. Miguel-Quesada, C. et al. Astrocytes adjust the dynamic range of cortical network activity to control modality-specific sensory information processing. Cell Rep. 42, 112950 (2023).

16. Pannasch, U., Derangeon, M., Chever, O. & Rouach, N. Astroglial gap junctions shape neuronal network activity. Commun. Integr. Biol. 5, 248–254 (2012).

17. Lanjakornsiripan, D. et al. Layer-specific morphological and molecular differences in neocortical astrocytes and their dependence on neuronal layers. Nat. Commun. 9, 1623 (2018).

18. Clavreul, S. et al. Cortical astrocytes develop in a plastic manner at both clonal and cellular levels. Nat. Commun. 10, 4884 (2019).

19. Ojalvo-Sanz, A. C., Pernia-Solanilla, C. & López-Mascaraque, L. Spatial organization of astrocyte clones: The role of developmental progenitor timing. Glia 72, 1290–1303 (2024).

20. Gonzales, D. L. et al. Touch-evoked traveling waves establish a translaminar spacetime code. Sci. Adv. 11, eadr4038 (2025).

21. Haberly, L. B. & Shepherd, G. M. Current-density analysis of summed evoked potentials in opossum prepyriform cortex. J. Neurophysiol. 36, 789–802 (1973).

22. Aizenman, C. D., Kirkwood, A. & Bear, M. F. A Current Source Density Analysis of Evoked Responses in Slices of Adult Rat Visual Cortex: Implications for the Regulation of Long-Term Potentiation. Cereb. Cortex 6, 751–758 (1996).

23. Manita, S. et al. A Top-Down Cortical Circuit for Accurate Sensory Perception. Neuron 86, 1304–1316 (2015).

24. El-Tabbal, M. et al. The extracellular matrix regulates cortical layer dynamics and cross-columnar frequency integration in the auditory cortex. *Commun*. Biol. 4, 322 (2021).

25. Rimehaug, A. E. et al. Uncovering circuit mechanisms of current sinks and sources with biophysical simulations of primary visual cortex. eLife 12, e87169 (2023).

26. Senzai, Y., Fernandez-Ruiz, A. & Buzsáki, G. Layer-Specific Physiological Features and Interlaminar Interactions in the Primary Visual Cortex of the Mouse. Neuron 101, 500–513.e5 (2019).

27. Baraibar, A. M. et al. Spatial organization of neuron-astrocyte interactions in the somatosensory cortex. Cereb. Cortex N. Y. N 1991 33, 4498–4511 (2023).

28. Oe, Y. et al. Distinct temporal integration of noradrenaline signaling by astrocytic second messengers during vigilance. Nat. Commun. 11, 471 (2020).

29. Serra, I. et al. Ca2+-modulated photoactivatable imaging reveals neuron-astrocyte glutamatergic circuitries within the nucleus accumbens. Nat. Commun. 13, 5272 (2022).

30. Fujii, Y., Maekawa, S. & Morita, M. Astrocyte calcium waves propagate proximally by gap junction and distally by extracellular diffusion of ATP released from volume-regulated anion channels. Sci. Rep. 7, 13115 (2017).

31. Bayraktar, E., Lopez-Pigozzi, D. & Bortolozzi, M. Calcium Regulation of Connexin Hemichannels. Int. J. Mol. Sci. 25, 6594 (2024).

32. De Vuyst, Wang, Decrock, De Bock & Et., A. Ca2+ regulation of connexin 43 hemichannels in C6 glioma and glial cells. Cell Calcium 10.1016/j.ceca.2009.07.002 (2009)

33. Eitelmann, S., Everaerts, K., Petersilie, L., Rose, C. R. & Stephan, J. Ca2+-dependent rapid uncoupling of astrocytes upon brief metabolic stress. Front. Cell. Neurosci. 17, 1151608 (2023).

34. Scemes, E. & Giaume, C. Astrocyte calcium waves: what they are and what they do. Glia 54, 716–725 (2006).

35. Alejandre-García, T., Kim, S., Pérez-Ortega, J. & Yuste, R. Intrinsic excitability mechanisms of neuronal ensemble formation. eLife 11, e77470 (2022).

36. Pérez-Ortega, J., Alejandre-García, T. & Yuste, R. Long-term stability of cortical ensembles. eLife 10, e64449 (2021).

37. Schnepel, P., Paricio-Montesinos, R., Ezquerra-Romano, I., Haggard, P. & Poulet, J. F. A. Cortical cellular encoding of thermotactile integration. Curr. Biol. 34, 1718–1730.e3 (2024).

38. Nicolelis, M. et al. Simultaneous encoding of tactile information by three primate cortical areas. Nat. Neurosci. 1, 621–30 (1998).

39. Pluta, S. R., Telian, G. I., Naka, A. & Adesnik, H. Superficial Layers Suppress the Deep Layers to Fine-tune Cortical Coding. J. Neurosci. 39, 2052–2064 (2019).

40. Sakata, S. & Harris, K. D. Laminar Structure of Spontaneous and Sensory-Evoked Population Activity in Auditory Cortex. Neuron 64, 404–418 (2009).

41. Poleg-Polsky, A., Mel, B. & Schiller, J., Polsky, A., Mel, B.W. & Schiller, J. Computational subunits in thin dendrites of pyramidal cells. Nat. Neurosci. 7, 621–627. Nat. Neurosci. 7, 621–7 (2004).

42. Long, K. H., Lieber, J. D. & Bensmaia, S. J. Texture is encoded in precise temporal spiking patterns in primate somatosensory cortex. Nat. Commun. 13, 1311 (2022).

43. Vecchia, D. et al. Temporal Sharpening of Sensory Responses by Layer V in the Mouse Primary Somatosensory Cortex. Curr. Biol. 30, 1589–1599.e10 (2020).

44. Andrade-Talavera, Y., Sánchez-Gómez, J., Coatl-Cuaya, H. & Rodríguez-Moreno, A. Developmental Spike Timing-Dependent Long-Term Depression Requires Astrocyte d-Serine at L2/3-L2/3 Synapses of the Mouse Somatosensory Cortex. J. Neurosci. Off. J. Soc. Neurosci. 44, e0805242024 (2024).

45. Meunier, C. et al. Contribution of Astroglial Cx43 Hemichannels to the Modulation of Glutamatergic Currents by D-Serine in the Mouse Prefrontal Cortex. J. Neurosci. 37, 9064–9075 (2017).

46. Esposito, G., Nozaradan, S., Kuzminova, A., Collignon, O. & Mouraux, A. Processing the fine-grained features of tactile textures involves the primary somatosensory cortex. Imaging Neurosci. 2, 1–15 (2024).

47. Lieber, J. D. & Bensmaia, S. J. High-dimensional representation of texture in somatosensory cortex of primates. Proc. Natl. Acad. Sci. U. S. A. 116, 3268–3277 (2019).

48. Tarvin, R. High-fidelity tactile transmission and hierarchical neural coding of touch. Acad. Neurosci. Brain Res. 2, (2026).

49. Muller, L., Chavane, F., Reynolds, J. & Sejnowski, T. J. Cortical travelling waves: mechanisms and computational principles. Nat. Rev. Neurosci. 19, 255–268 (2018).

50. Rasmussen, R. N., Asiminas, A., Carlsen, E. M. M., Kjaerby, C. & Smith, N. A. Astrocytes: integrators of arousal state and sensory context. Trends Neurosci. 46, 418–425 (2023).

51. Degl’Innocenti, E. & Dell’Anno, M. T. Human and mouse cortical astrocytes: a comparative view from development to morphological and functional characterization. Front. Neuroanat. 17, 1130729 (2023).

52. Boitier, E., Rea, R. & Duchen, M. R. Mitochondria Exert a Negative Feedback on the Propagation of Intracellular Ca2+ Waves in Rat Cortical Astrocytes. J. Cell Biol. 145, 795–808 (1999).

53. Cooper, M. L. et al. Astrocytes connect specific brain regions through plastic networks. Nature 655, 183–191 (2026).

54. Ji, R.-R., Berta, T. & Nedergaard, M. Glia and pain: is chronic pain a gliopathy? Pain 154 **Suppl 1**, S10–S28 (2013).

55. Wetzel, C. et al. A stomatin-domain protein essential for touch sensation in the mouse. Nature 445, 206–209 (2007).

56. Carrillo-Reid, L., Miller, J. K., Hamm, J. P., Jackson, J. & Yuste, R. Endogenous Sequential Cortical Activity Evoked by Visual Stimuli. J. Neurosci. 35, 8813–8828 (2015).

57. Zaforas, M. et al. Protocol for stimulating specific rodent limb receptive fields while recording in vivo somatosensory-evoked activity. STAR Protoc. 5, 102972 (2024).

58. Barnett, L. & Seth, A. K. The MVGC multivariate Granger causality toolbox: a new approach to Granger-causal inference. J. Neurosci. Methods 223, 50–68 (2014).

59. Fedchyshyn, M. J. & Wang, L.-Y. Activity-dependent changes in temporal components of neurotransmission at the juvenile mouse calyx of Held synapse. J. Physiol. 581, 581–602 (2007).

60. Dorostkar, M. M., Dreosti, E., Odermatt, B. & Lagnado, L. Computational processing of optical measurements of neuronal and synaptic activity in networks. J. Neurosci. Methods 188, 141–150 (2010).

