## Extended Figures for "Astrocytes constrain neuronal ensembles encoding sensory modalities"

### Extended Data Fig. 1

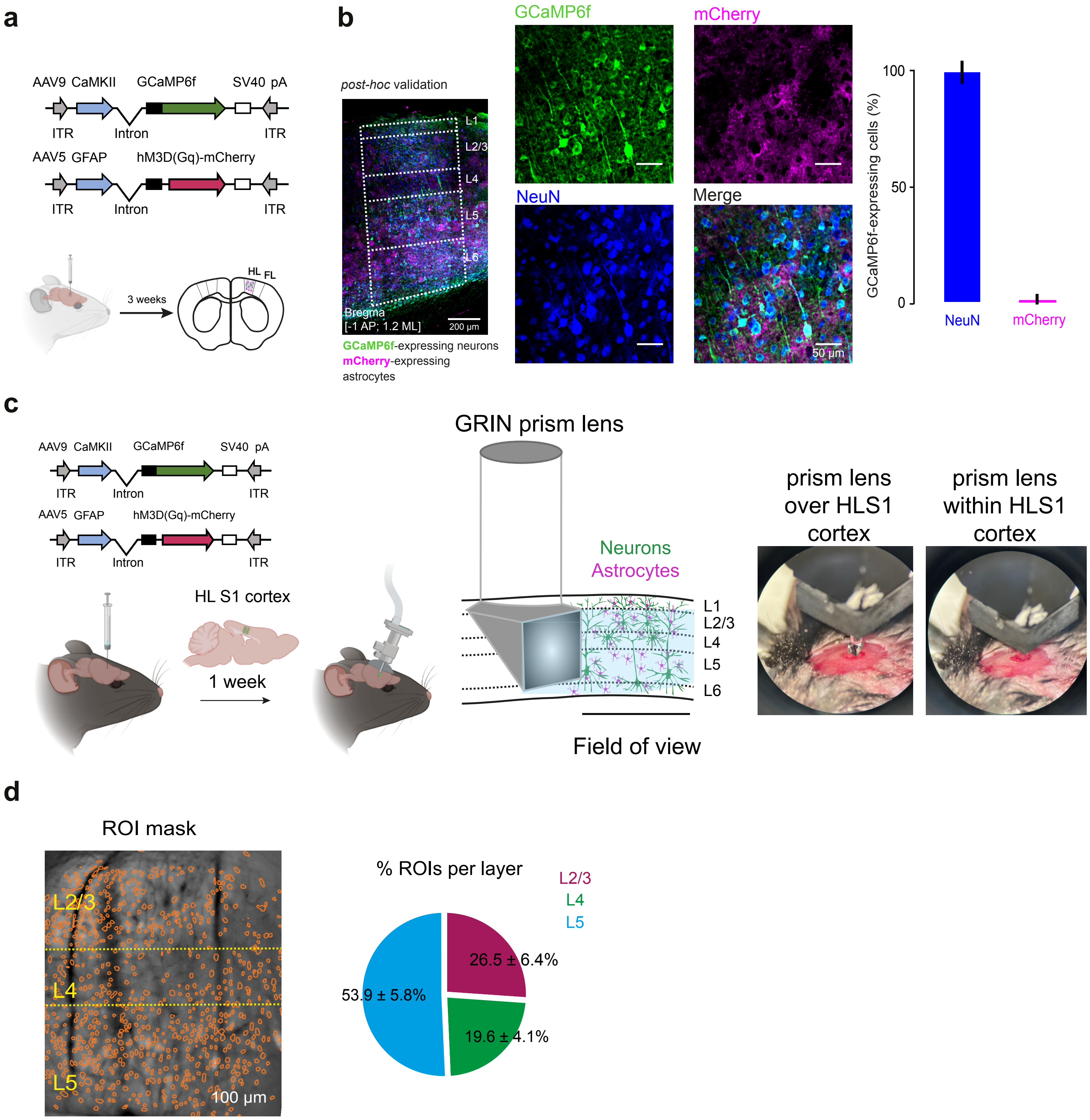



**Extended Data Fig. 1: Experimental strategy for chemogenetic perturbation of astrocytes and miniscope calcium imaging in the S1 HLCx. a**, Viral delivery: AAV9-CaMKII-GCaMP6f was used to express GCaMP6f in excitatory neurons, whereas AAV5-GFAP-hM3D(Gq)-mCherry was used to selectively express the excitatory DREADD hM3D(Gq) in astrocytes. **b,** Confocal image showing S1 HLCx expression of the two sensors (GFP in green, mCherry in magenta, NeuN in blue, and merge) across cortical layers. Dotted lines represent cortical layers. Inset from L5 neurons showing IF against GFP, mCherry, NeuN or merged. Quantification confirmed selective neuronal and astrocytic expression of the respective viral constructs. Scale bars, 200 µm and 50 µm. **c,** Schematic of GRIN prism lens implanted in the HL-S1 cortex for calcium imaging across cortical layers. **d,** Representative field of view with ROI segmentation used for calcium imaging analyses and distribution of recorded neurons across cortical layers. Scale bar, 100 µm. n = 5 mice.

### Extended Data Fig. 2

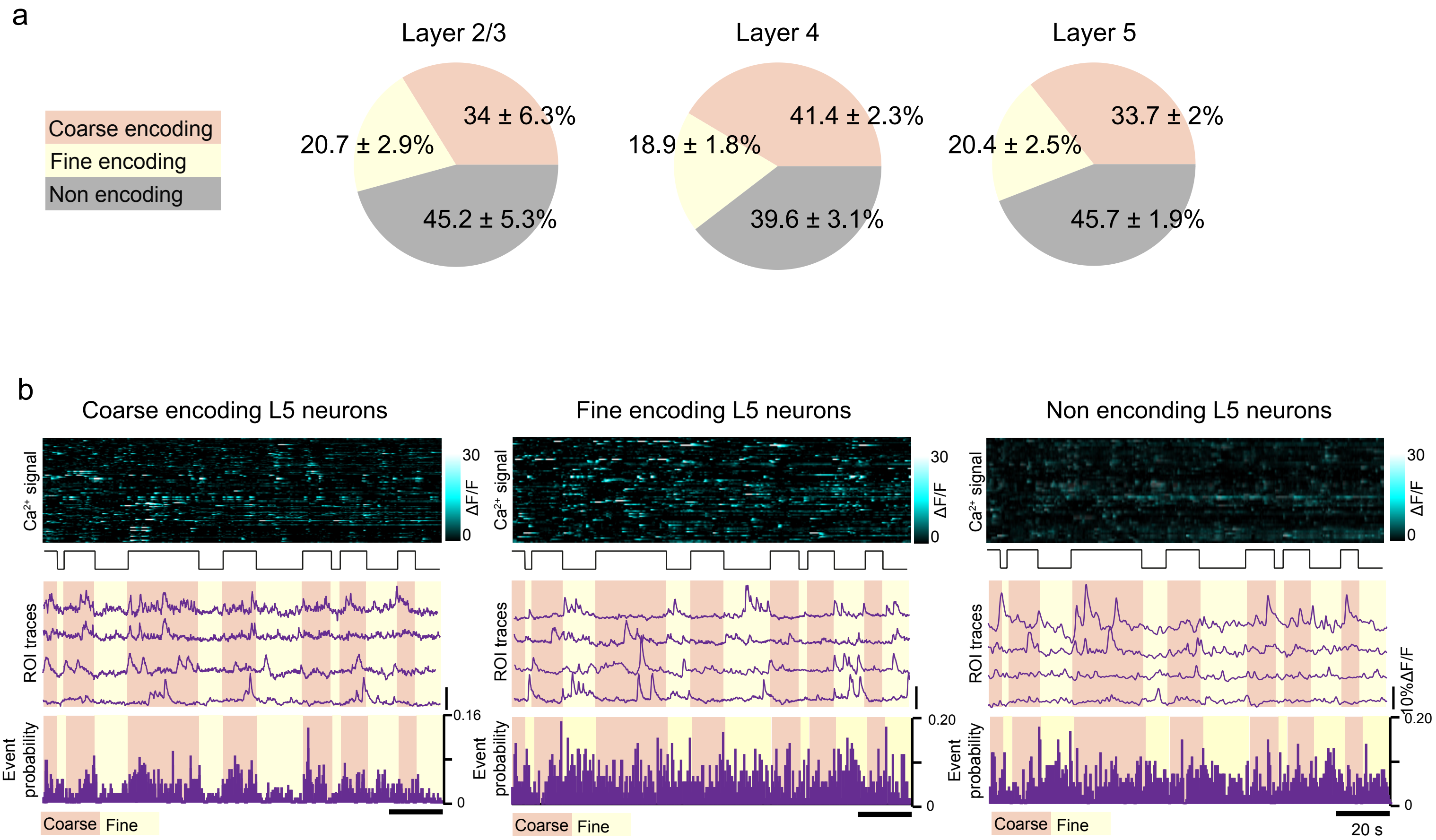



**Extended Data Fig. 2: Astrocyte perturbation alters texture population encoding within L5 during fine texture discrimination.** **a,** Percentages of coarse, fine and non-encoding neurons within the L2/3, L4 and L5 population. **b,** Representative datasets for coarse-encoding, fine-encoding and non-encoding neurons. Panels show (top) population heat maps of calcium responses, (middle) representative ROI traces, and (bottom) event probability over time aligned to texture transition.

### Extended Data Fig. 3

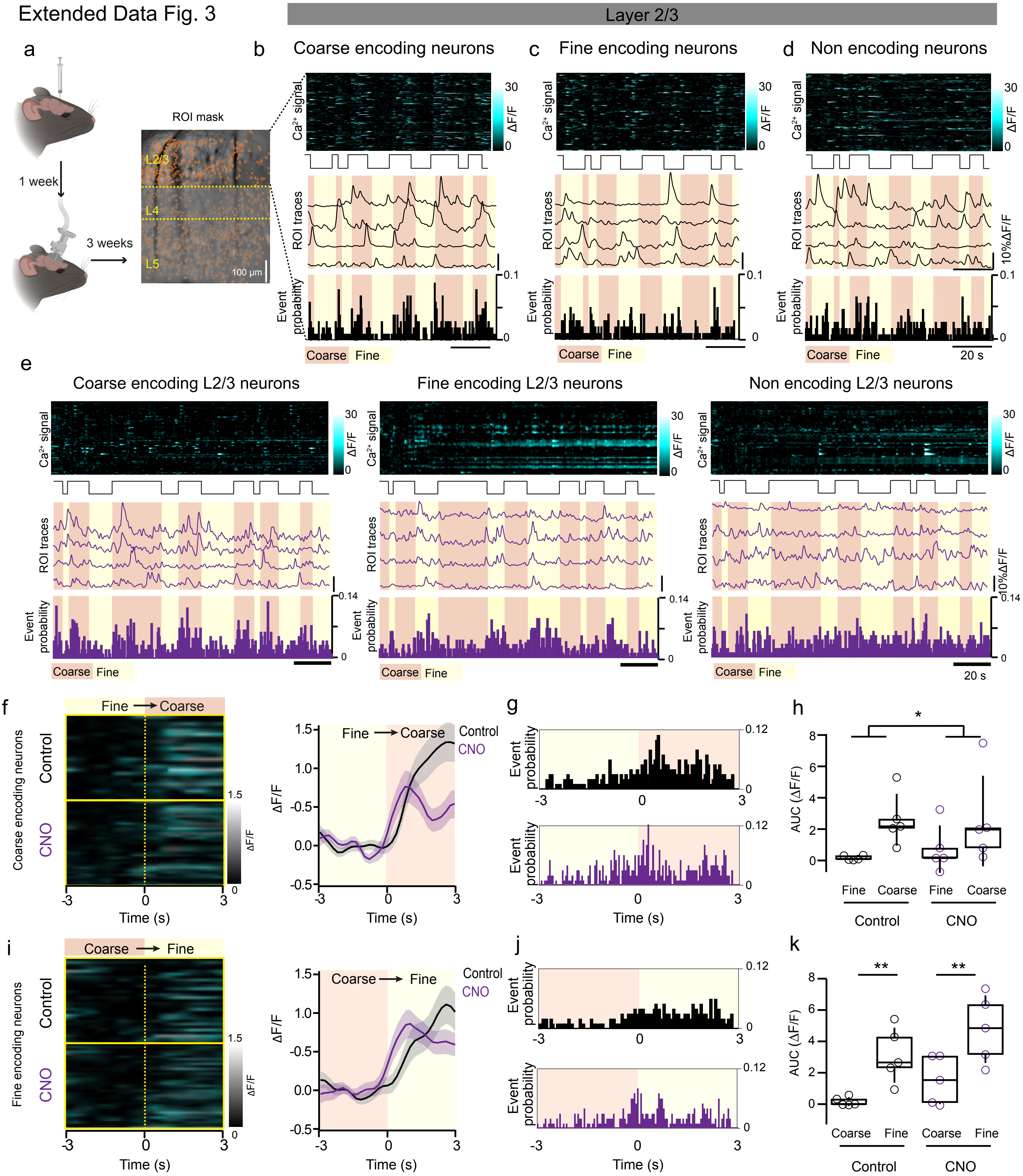



**Extended Data Fig. 3: Astrocyte perturbation largely preserves texture-related activity in L2/3.** **a,** L2/3 field of view and ROI mask obtained through the GRIN prism lens. **b-d,** Representative datasets of coarse-encoding (b), fine-encoding (c) and non-encoding neurons (d) from L2/3 ROIs under basal condition. Panels show population heat maps of $Ca^{2+}$ responses (top), representative ROI traces (middle), and event probability (bottom) over time aligned to texture transition. **e,** Same representation but for L2/3 neurons following CNO application. **f,** Left: heatmap of $Ca^{2+}$ activity from coarse-encoding neurons during transition from fine to coarse texture (± 3 second window) under baseline conditions (top) and following CNO (bottom). Right: averaged fluorescence traces during transition for the coarse-encoding population (control: black, CNO: purple). **g,** Event probability across the same transition period. **h,** Quantification of the AUC of $Ca^{2+}$ responses during transition epochs for coarse-encoding population. **i,** Left: heatmap of $Ca^{2+}$ activity from fine-encoding neurons during transition from coarse to fine texture (± 3 second window) under baseline conditions (top) and following CNO (bottom). Right: averaged fluorescence change during transition for the fine-encoding population (control: black, CNO: purple). **j,** Event probability across the same transition period. **k,** Quantification of the AUC of $Ca^{2+}$ responses during transition epochs for the fine-encoding population. Mixed-effects model; **$p < 0.01$; *$p < 0.05$; $n = 5$ mice.

### Extended Data Fig. 4

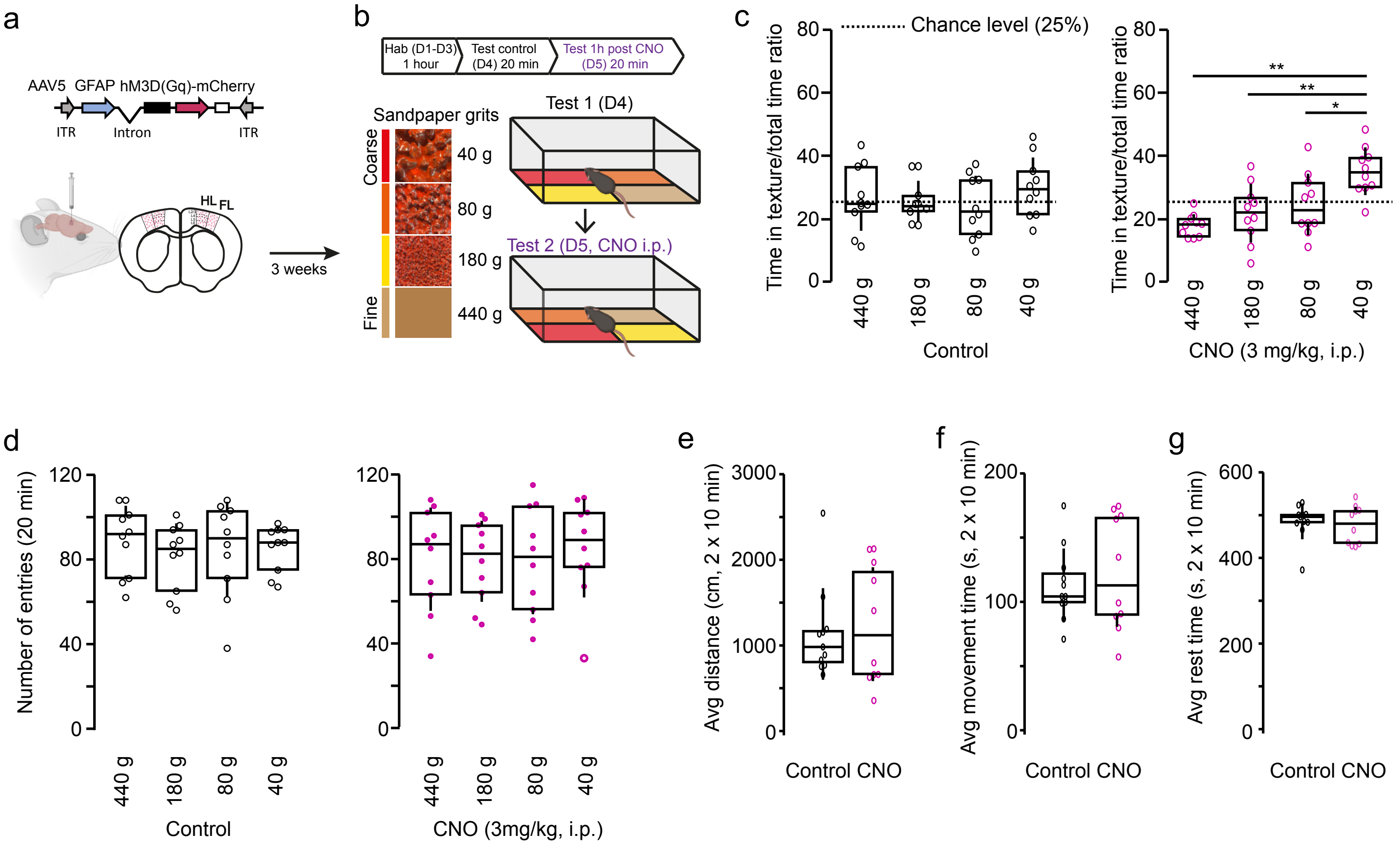


**Extended Data Fig. 4: S1 astrocyte perturbation alters texture preference during sensory-guided behaviour. a,** Gq-DREADDs are specifically expressed in cortical astrocytes within fore/hindlimb cortical representation by bilateral injection of AAVs. **b,** Representation of the open field and the different sandpaper grits placed on the arena floor for the texture discrimination and schematic of experimental protocol. **c,** Quantification of the time spent in each quadrant during the recorded period. The dotted line represents the chance level of 25%. Left (black): in control conditions, mice do not exhibit preference for any specific texture as observed by similar time spent in the different quadrants. Right (purple): chemogenetic activation of astrocytes with CNO (i.p., 3 mg/kg, 1 hour before the experiment) shows decreased time spent in the fine texture quadrant. **d,** Number of entries to each texture quadrants in control (black) and after CNO (magenta) during the 20 minutes recording. Averaged travelled distance **(e)**, averaged movement time **(f)** and averaged rest time **(g)** within the open field in both conditions (control and CNO). Data calculated as an average of the two blocks of 10 min recording periods. Dots represent values from individual animals. One-way ANOVA followed by Tukey´s post hoc; $*p < 0.05$, $**p < 0.01$; $n = 10$ mice.

### Extended Data Fig. 5

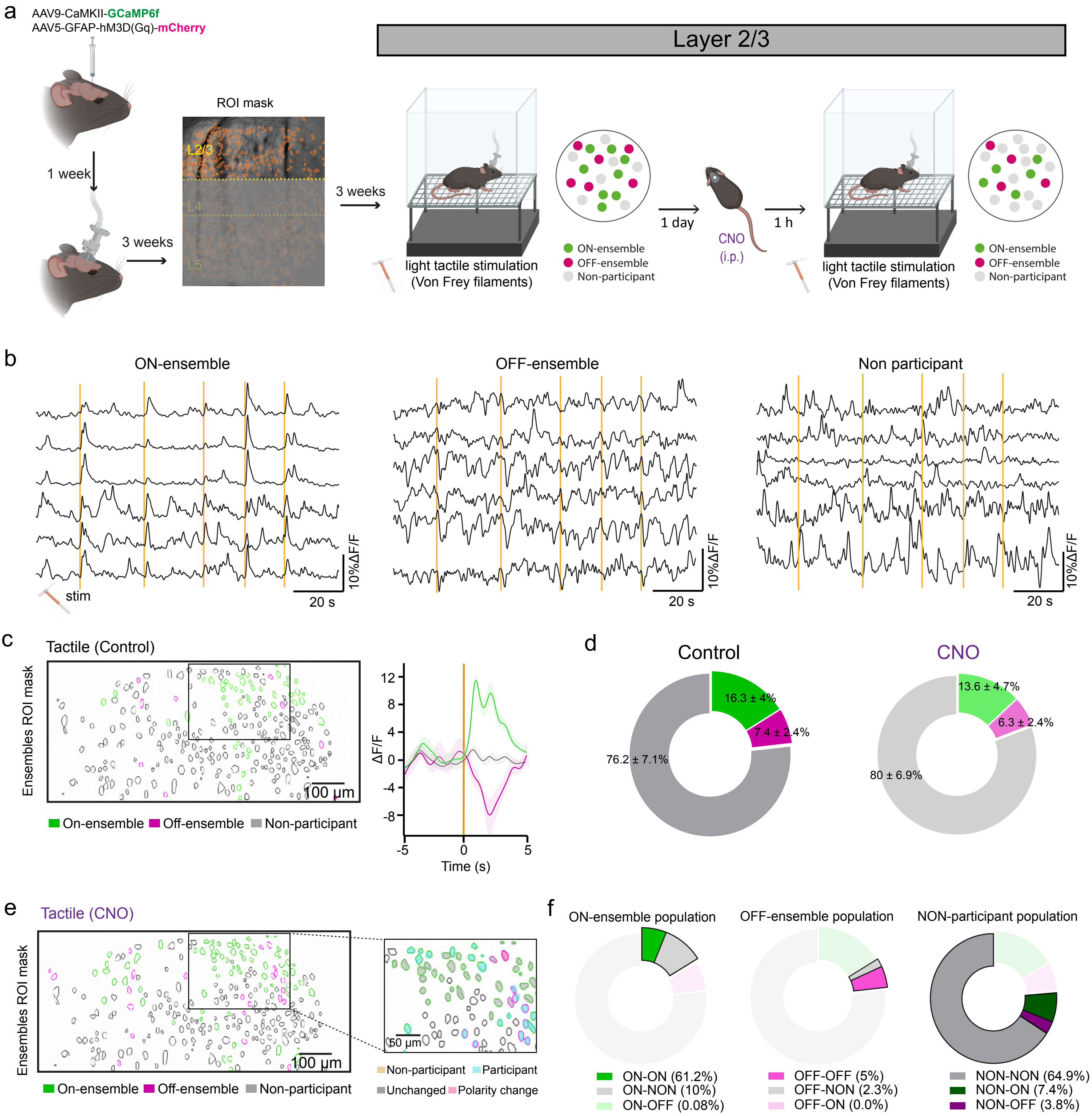



**Extended Data Fig. 5: Astrocyte perturbation largely preserves L2/3 tactile-evoked neuronal ensembles.** **a,** Experimental design showing in vivo calcium imaging during light tactile stimulation with von Frey filaments. **b,** Examples of ROI traces from each population encoding showing ON, OFF and non responsive neurons. **c,** Left: Example of a L2/3 field-of-view obtained with miniscope showing the spatial map distribution of ON (green), OFF (magenta) and Non participant (gray). Right: Average traces from ON, OFF and non participant neurons showing the response to Von Frey filament stimulation (4 g). **d,** Percentage of units participating in each ensemble in control or CNO condition. **e,** The same ROI mask shown in c after CNO. Magnification shows the change in responsiveness of individual ROIs. Note that most in L2/3 ROIs maintain their type of response after CNO. **f,** Percentage of ensemble transition from the control population after CNO.

### Extended Data Fig. 6

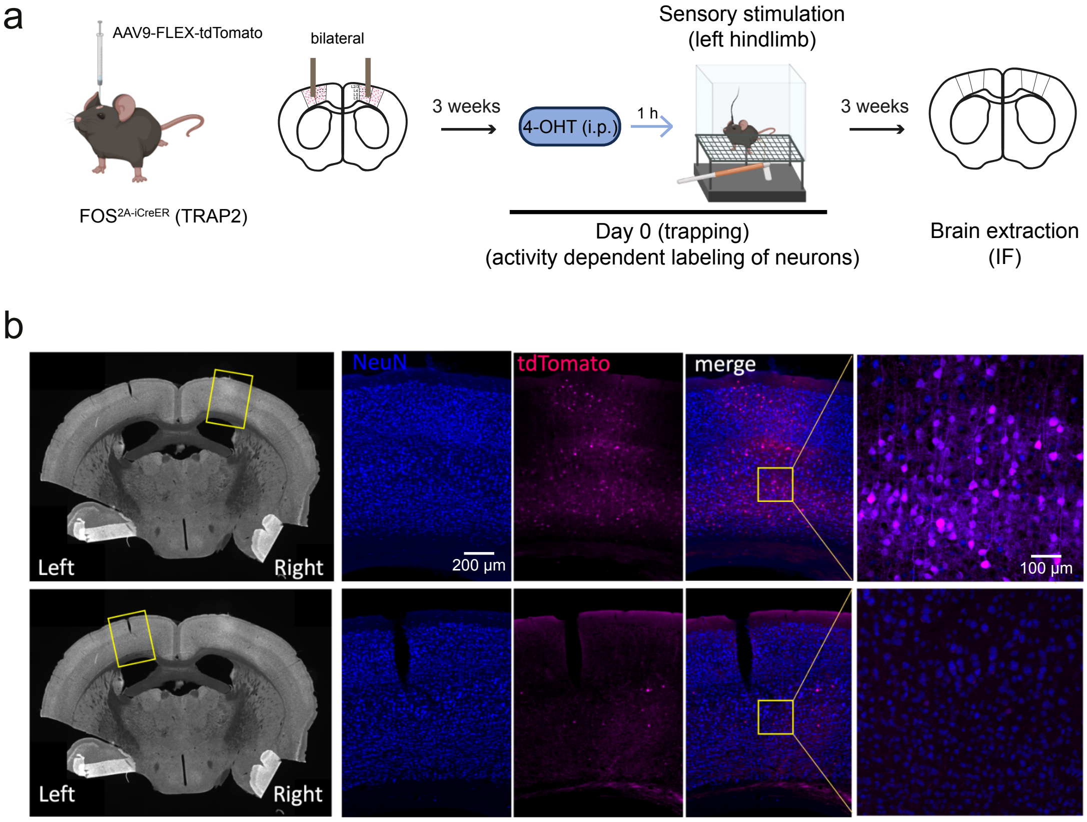


**Extended Data Fig. 6: Activity-dependent labeling of hindlimb-responsive neurons in S1. a,** Experimental design for activity-dependent neuronal tagging using the TRAP2 system. Fos2A-iCreER (TRAP2) mice received bilateral injections of AAV9-FLEX-tdTomato within S1 HLCx. Three weeks later, neurons activated by left hindlimb sensory stimulation (4 g, Von Frey filament) were permanently labeled through administration of 4-hydroxytamoxifen (4-OHT, i.p., 50 mg/kg) one hour before sensory stimulation. Brains were collected three weeks after labeling for histological analysis. **b,** Representative coronal section showing S1 HLCx neurons expressing tdTomato labeled during trapping protocol in the contralateral hemisphere (right) but not in the ipsilateral hemisphere (left). Labeled cells are distributed across cortical layers (L2/3-L6) in the hindlimb region of the primary somatosensory cortex. Scale bars: 200 µm (left) and 100 µm (right).

### Extended Figure 7

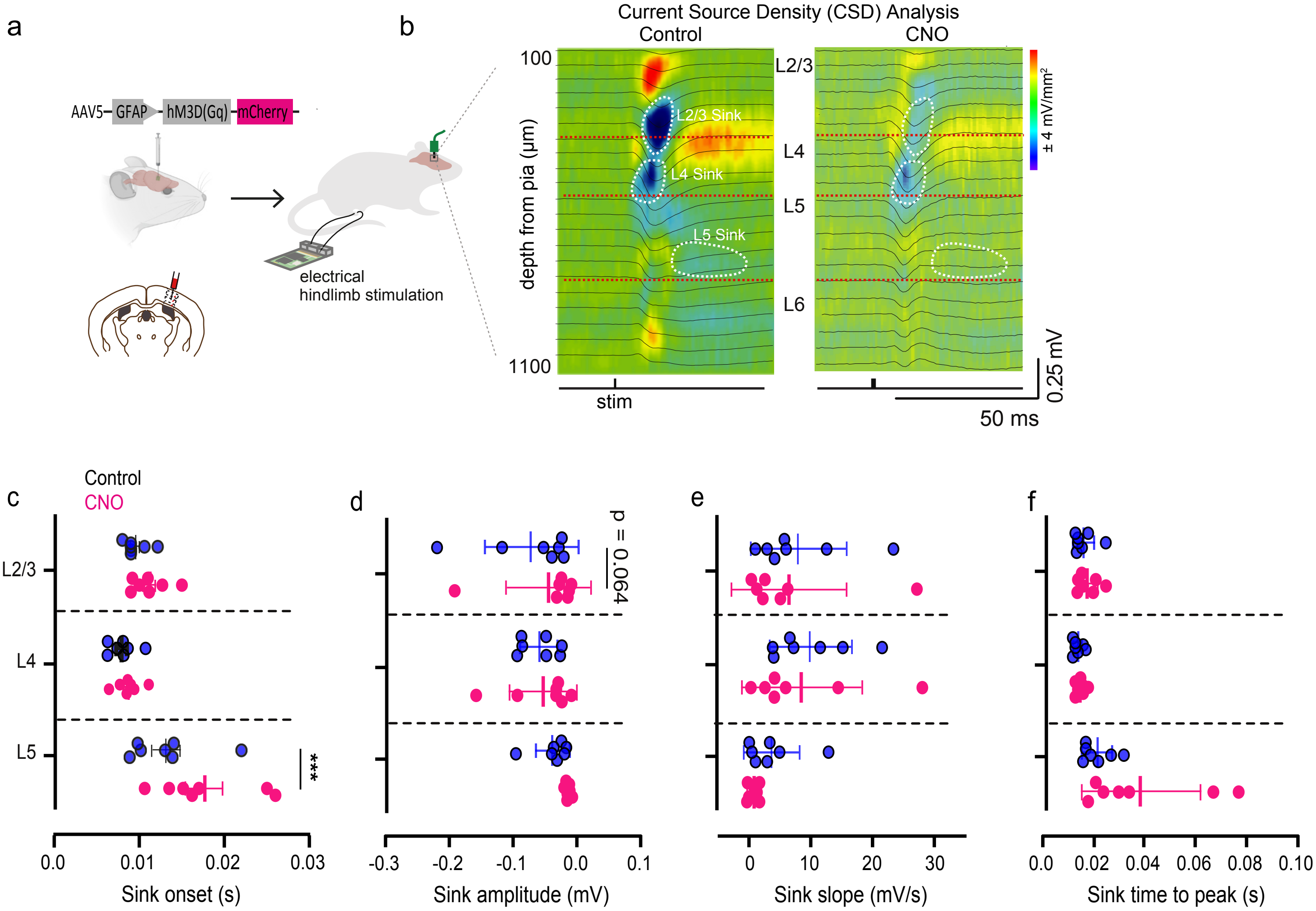


**Extended Data Fig. 7: Astrocyte perturbation impairs the strength and translaminar flow of sensory-evoked cortical potentials. a,** Experimental setup combining astrocyte-specific expression of hM3D(Gq)-mCherry in the hindlimb region of the primary somatosensory cortex (S1HL) with in vivo electrophysiological recordings during electrical stimulation of the contralateral hindlimb. **b,** Current source density (CSD) profiles showing stimulus-evoked current sinks in layers 2/3, 4 and 5 under control conditions and after CNO-mediated astrocyte activation. Quantification of different sink parameters across layers: **(c)** onset, **(d)** amplitude, **(e)** slope and **(f)** time to peak. Mean ± s.e.m.; t-test *** $p < 0.001$.

### Extended Data Fig. 8

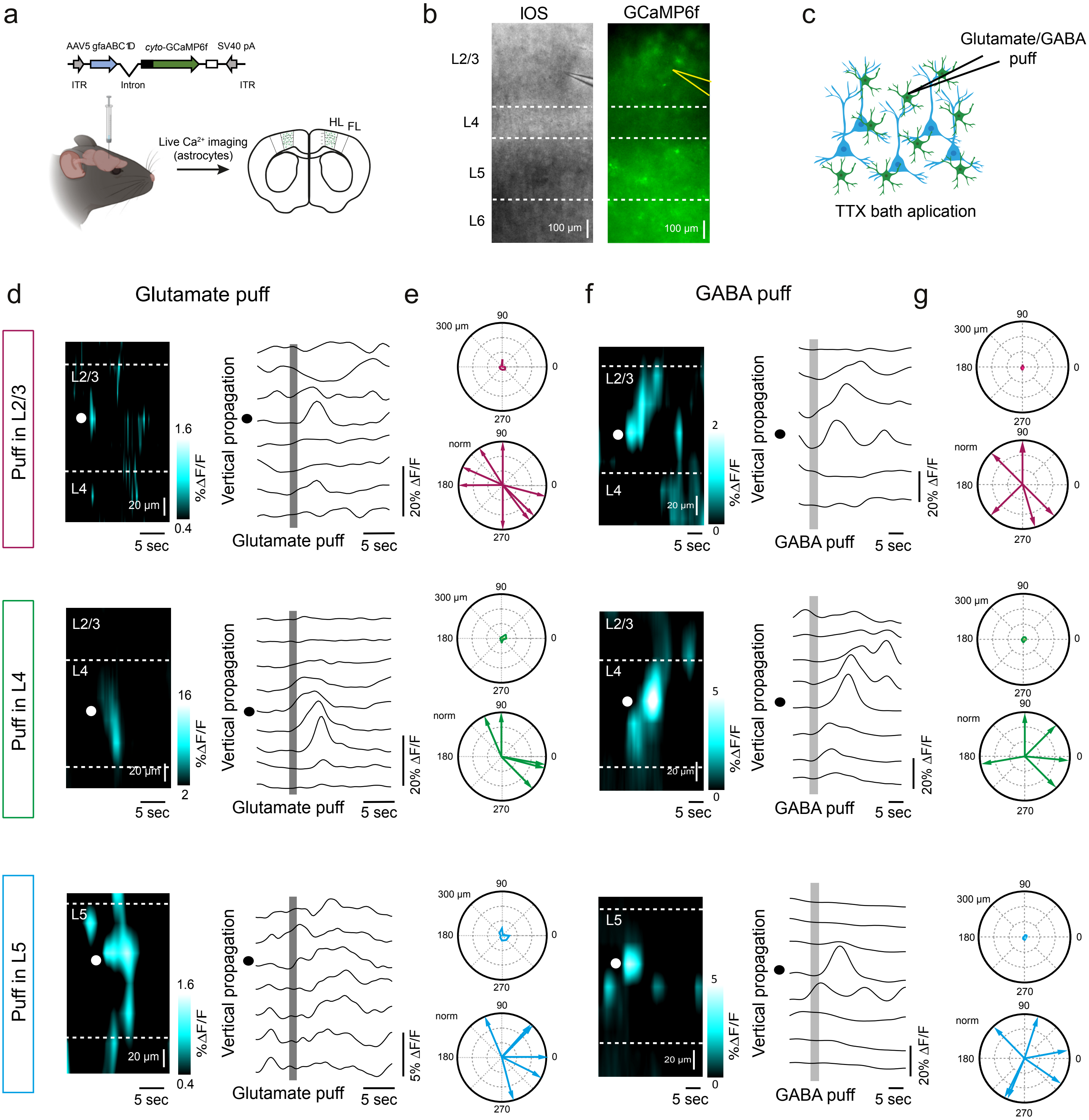



**Extended Data Fig. 8: Layer-dependent propagation of astrocytic signals evoked by glutamatergic and GABAergic application. a,** Experimental strategy for ex vivo calcium imaging of cortical astrocytes expressing GCaMP6f under the control of the gfaABC1D promoter. **b,** Intrinsic optical signal (IOS) from brain slices showing cortical layers (dashed lines) and pipette position alongside the fluorescence image showing the expression of GCaMP6f in astrocytes. **c,** Schematic of astrocytic and neuronal network. **d,** Effect of Glut application across layers on astrocytic calcium propagation. Left: Representative astrocytic calcium responses elicited by local puff application in L2/3, L4. Right: Heatmap of the respective puff illustrating the spatial spread and temporal dynamics of Glut-evoked calcium signals. Black or white dots indicate the place of puff and vertical shaded grey bar indicates the time of the puff. **e,** Polar plots depict the directional distribution of calcium signal propagation. **f,** Effect of GABA application across layers on astrocytic calcium propagation. Left: Representative astrocytic calcium responses elicited by local puff application in L2/3, L4. Right: Heatmap of the respective GABA puff illustrating the spatial spread and temporal dynamics of evoked calcium signals. Black or white dots indicate the place of puff and vertical shaded grey bar indicates the time of the puff. **g,** Polar plots depict the directional distribution of calcium signal propagation. Glut: L2/3 8 cells from 4 mice, L4 5 cells from 3 mice, L5 6 cells from 3 mice. GABA: L2/3 5 cells from 3 mice, L4 5 cells from 3 mice, L5 6 cells from 4 mice.

### Extended Data Fig. 9

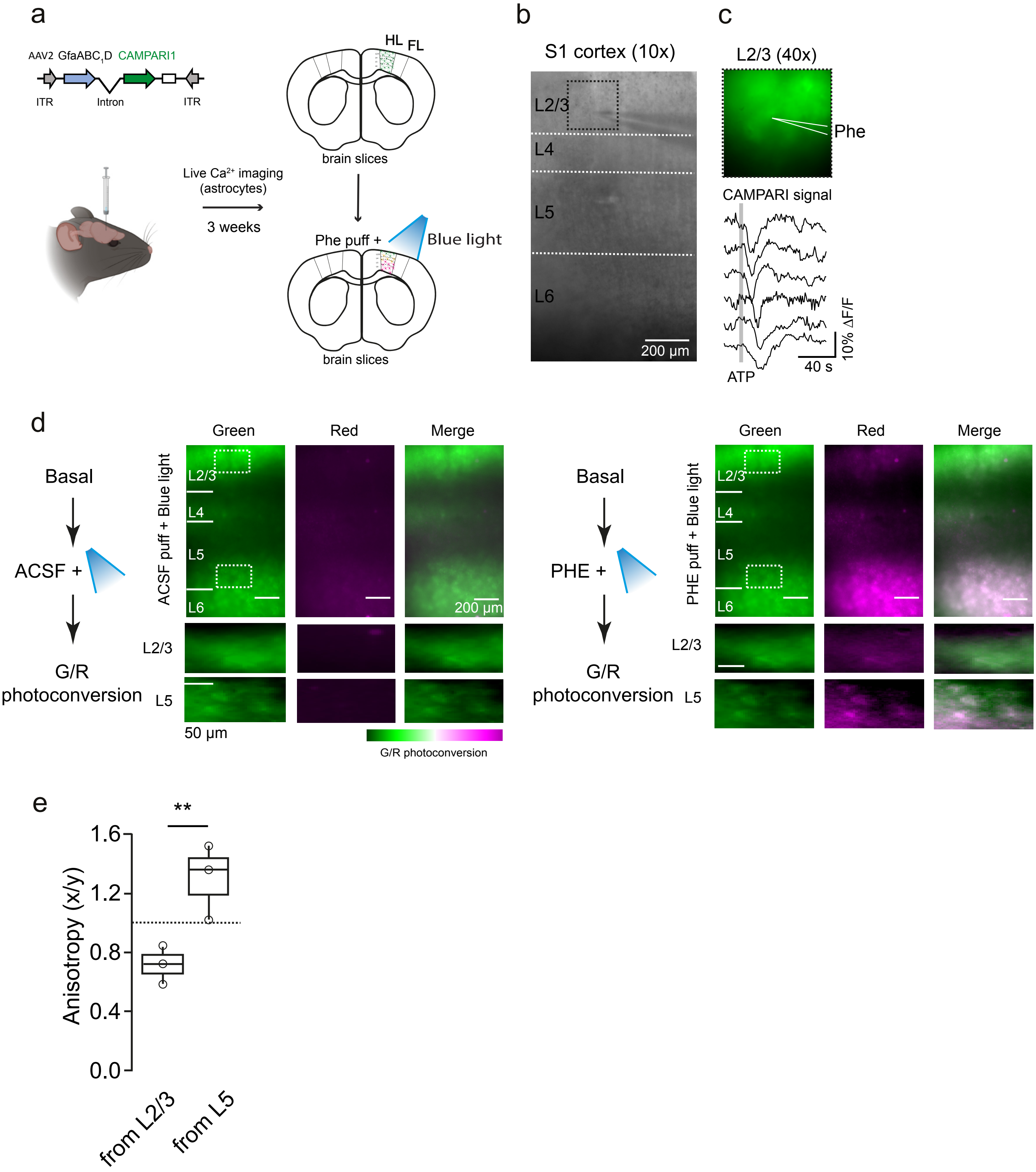



**Extended Data Fig. 9: Astrocyte event propagation across S1 layers observed with CAMPARI. a,** Schematic of experimental design showing AAV injection of CAMPARI exclusively in astrocytes alongside the designed protocol for concomitant PHE puff application and 405 nm light stimulation in brain slices. **b,** IOS imaging showing cortical layers and pipette placement. **c,** Inset of the area surrounded by the dotted square in a showing the expression of the CAMPARI sensor and the pipette. Traces from individual astrocytes showing the decrease in fluorescence in the green channel after PHE stimulation (grey area). **d,** Images showing S1 HLCx (10x) with the green/red (colored in magenta) photoconversion after PHE puff. Top: panels showing green and red channels after ACSF stimulation of either L2/3 astrocytes or L5 astrocytes (denoted by dashed squares). Insets represent the place where PHE pipette was placed and zoom in on the right. Bottom: same field of view as top but after PHE stimulation. Note the photoconversion of green to red across layers. **e,** Anisotropy of photoconversion showing a vertical network when stimulation was applied in L2/3. n = 3 slices from 3 mice.

### Extended Data Fig. 10

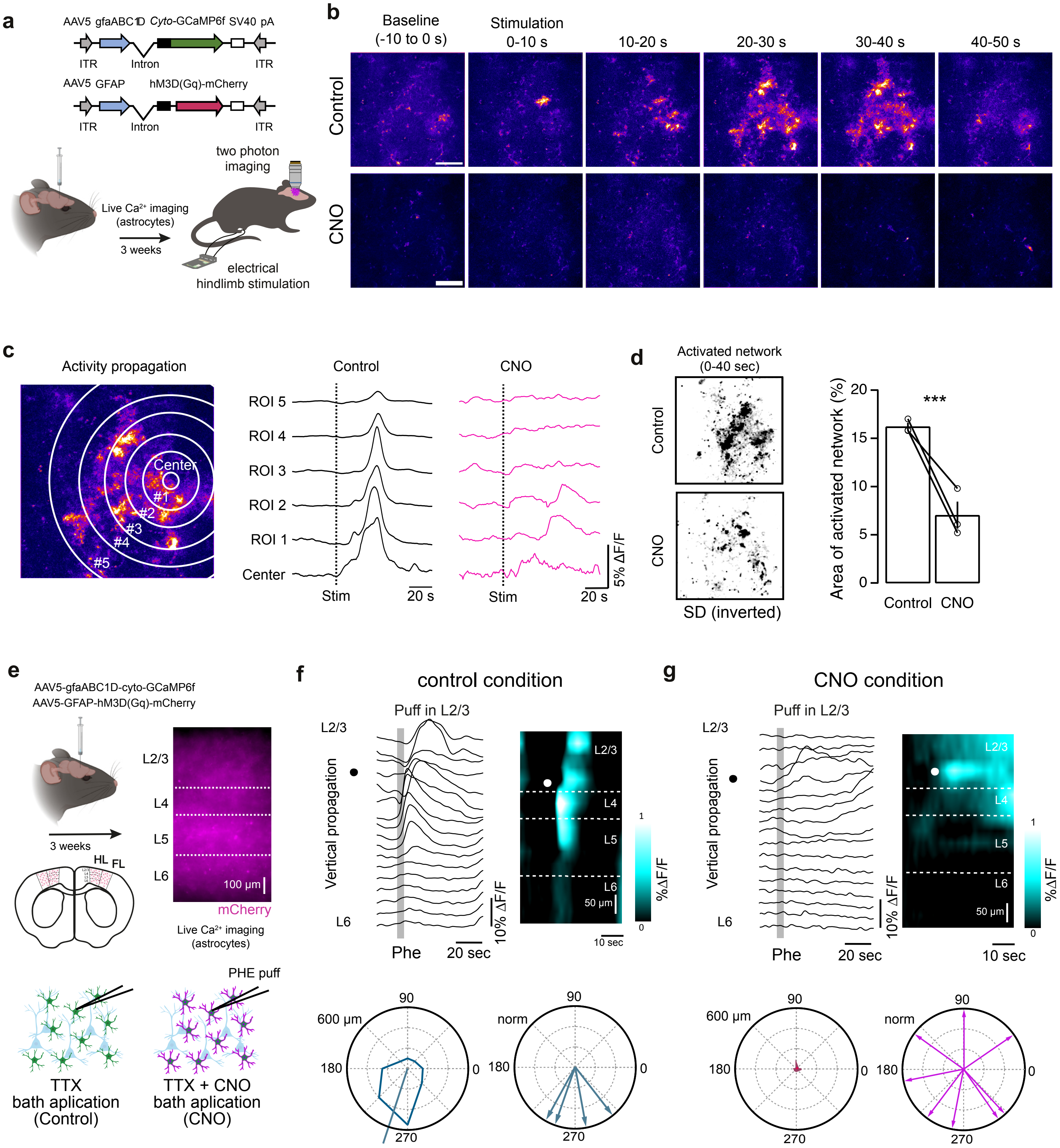



**Extended Data Fig. 10: Chemogenetic activation of cortical astrocytes disrupts network spread of calcium activity. a,** Schematic of the in vivo 2-photon imaging. **b,** Pseudocolor images showing GCaMP6f signal in L2/3 astrocytes during basal condition and in response to 3 mA stimulation before or under chemogenetic astrocyte activation (CNO). Scale bar: 50 µm. **c,** Area of the activated network induced by peripheral stimulation. **d,** Viral strategy and brain slice schematic. **e,** IOS signal of the S1 HLCx obtained from a brain slice alongside the mCherry signal associated with the Gq-DREADD expression in astrocytes. **f,** Calcium spread within the astrocytic network in response to PHE puffs and its vector spread in basal (control) conditions and (g) after CNO application (magenta). a-d: n = 3 mice. f: n = 4 cells from 3 mice. g: n = 8 cells from 5 mice.
